# Quantitative PCR detection of AsCas12a crRNA in cells and virus-like particles

**DOI:** 10.64898/2026.12.12.773490

**Authors:** Sofiia E. Borovikova, Mikhail V. Shepelev, Natalia A. Kruglova

## Abstract

The AsCas12a nuclease represents a powerful tool for precise genome editing. Virus-like particles (VLPs) are emerging as one of the most promising vehicles for the transport of genome editors into eukaryotic cells. The ultimate success of this platform relies on optimizing VLP cargo engineering, specifically achieving high-efficiency packaging of guide RNAs. However, while quantification protocols exist for the longer SpCas9 sgRNAs, the short crRNA of AsCas12a has remained difficult to detect and quantify via standard quantitative PCR (qPCR). Here, we present a qPCR-based detection method for short crRNAs enabled by long linear reverse transcription primers. To overcome the limitations of conventional physical VLP quantification (such as p24/p30 assays), we evaluated a genetic normalization strategy using three reference candidates: cellular 5S rRNA, an exogenous luciferase RNA spike-in, and a lentiviral reporter. By applying these normalization benchmarks across four distinct VLP variants, we systematically evaluated how different promoters (Pol II vs. Pol III) and multiplexed spacer architectures influence packaging efficiency. Among the tested candidates, normalization to the lentiviral reporter yielded the most robust alignment with downstream genomic editing efficiency. Furthermore, we demonstrate a significant reduction in crRNA stability within VLPs in the absence of the AsCas12a protein core. This multi-reference approach demonstrates that genetic normalization, in future combination with physical particle quantification, provides a comprehensive standard for therapeutic VLP quality control.

## 1. Introduction

Class 2 type II Streptococcus pyogenes Cas9 (SpCas9) and type V Acidaminococcus sp. Cas12a (AsCas12a) nucleases have gained the most widespread adoption in biomedical research and biotechnology [1]. AsCas12a nuclease (formerly known as Cpf1) is of par-ticular interest for therapeutic genome editing [2] due to lower off-target activity as compared to SpCas9 [3] and its intrinsic ability to process CRISPR array. The latest feature allows AsCas12a to produce mature crRNAs without the aid of accessory effector proteins or trans-activating RNA (tracrRNA) [4], making it highly suitable for multiplex genome editing [5]. In contrast to SpCas9, which recognizes a G-rich protospacer adjacent motif (PAM) 5′-NGG-3′ at the 3’-end of the protospacer, AsCas12a utilizes T-rich PAM (5’-TTTV-3’) at the 5’-end of the protospacer and induces double strand breaks resulting in the staggered DNA ends with the protruding 3’-end [6]. The AsCas12a guide RNA (hereafter referred to as crRNA) is approximately 42–44 nucleotides long and comprises two distinct regions: a 5′-conservative scaffold (19 nt) and a 3′-spacer (23–25 nt) [2]. The scaffold folds into a conserved pseudoknot architecture responsible for anchoring the crRNA to the WED and RuvC domains of the AsCas12a protein [7]. The crRNA spacer dictates target DNA recognition through complementary base pairing with the target strand.

For biomedical applications, delivering CRISPR/Cas systems as RNP complexes is considered the safest approach by minimizing off-target effects and eliminating the risk of foreign DNA integration into the host genome [8]. Despite these benefits, it faces severe physicochemical barriers during macromolecular delivery into target cells. One of the most promising approaches for nuclease delivery into cells in the form of RNP complexes is the use of virus-like particles (VLPs). These particles form due to the intrinsic self-assembly capability of the lentiviral structural polyprotein Gag [9]. While their architecture is identical to the capsids of wild-type viruses, VLPs are completely lacking the viral genome. To actively recruit Cas proteins into the assembling particles, various strategies have been developed based on the engineering of chimeric (fusion) constructs, such as Gag-Cas9, Vpr-Cas9, FRB-Cas9, and other variants [10,11]. In particular, the modular NanoMEDIC platform utilizes a system of chemically inducible heterodimerization between the FKBP12 domain (fused to Gag) and the FRB domain (fused to the Cas nuclease) [12]. The addition of a small-molecule AP21967 induces FRB-FKBP12 dimerization thus ensuring efficient packaging of the RNP into the assembling capsid, whereas the guide RNA is encapsulated passively, being retained as part of the pre-formed RNP complex.

We have previously developed AsCas12a nuclease NanoMEDIC VLPs and showed efficient editing of reporter and endogenous loci in different cell types [13]. Specifically, we harnessed the ability of AsCas12a to process CRISPR arrays and expressed crRNAs as a part of the Pol II transcript under the control of the strong CMV promoter. Assembly of VLPs occurs in the cytoplasm therefore we hypothesized that such transcripts once ex-ported into the cytoplasm would be processed by AsCas12a thereby increasing the packaging of mature crRNAs into VLPs. However, the direct experimental verification of the increased crRNA levels in NanoMEDIC VLPs requires the development of the crRNA quantification methods.

Hence, a direct quantitative assessment of crRNA packaging efficiency into VLPs remains critically important for a comprehensive characterization of the system. Numerous methods are available for evaluating and comparing RNA levels in various samples [14]. Reverse transcription followed by quantitative polymerase chain reaction (RT-qPCR) offers the high precision necessary to detect minor quantitative differences. While PCR detection strategies for the guide RNAs of the SpCas9 nuclease have been widely described in cells and VLPs [15–17], analogous protocols for AsCas12a systems are currently lacking. Due to the short length of mature AsCas12a crRNA (approximately 42–44 nucleotides (nt)), a standard primer design is inapplicable, thereby requiring the development of specialized methodological approaches.

In this study, we developed an approach for AsCas12a crRNA detection in cells and in VLPs using long crRNA-specific primers for RT followed by SYBR Green-based qPCR. To validate the methodology, we used crRNAs targeting the CCR5 and CXCR4 genes, which are promising targets for HIV gene therapy [18]. To compare different VLP types based on their crRNA abundance, we developed and compared three methods for nor-malization of amplification data using an endogenous 5S ribosomal RNA (rRNA), an exogenously spike-in control RNA (in vitro synthesized fragment of firefly luciferase (FLuc) cDNA) and a lentiviral RNA reporter. We successfully applied the developed method to evaluate crRNA stability in cells depending on the presence of the AsCas12a protein and showed dramatic increase in the crRNA abundance in cells in the presence of the nuclease. Furthermore, we used the designed RT/qPCR strategy for direct quantifi-cation of crRNA levels in different types of VLPs and showed that expression of the crRNA under the control of the Pol II CMV promoter using transcripts with three and six spacer copies in an array provides higher levels of crRNA in the VLPs as compared to the Pol III (U6) promoter. Moreover, crRNA levels in VLPs were related to the increased editing efficiency of these VLPs.

## 2. Results

### 2.1 qPCR and reverse transcription primer design for AsCas12a crRNA detection

To develop and validate the method for qPCR detection of the AsCas12a crRNA, we selected two crRNAs targeting HIV-1 co-receptor genes CCR5 and CXCR4 that are crucial therapeutic targets for HIV gene therapy and were efficiently targeted by AsCas12a NanoMEDIC VLPs [13]. Hereafter, the crRNA targeting the CXCR4 gene is referred to as crRNA-X4, and the crRNA targeting the CCR5 gene is referred to as crRNA-R5. When transcribed from the U6 promoter the expected length of the AsCas12a crRNA is approximately 51 nt (Figure 1a), making it too short for the detection via qPCR. To increase the length of the AsCas12a crRNA qPCR product, we adapted a long reverse transcription (RT) primer, originally designed for miRNA detection [19]. As exemplified by the crRNA-R5 detection, this primer (RT oligo, Figure 1a) extends the length of the RT product to 77 nt, thus enabling the reliable detection of a longer product by qPCR (Figure 1a). RT oligo contains a 5’-extension (shown in blue and black) and 3’-parts that is complementary to the specific crRNA spacer sequence (shown in red). For qPCR we used a primer pair with universal forward primer (Figure 1a, qPCR-Fw, shown in blue) complementary to the extension introduced by RT oligo and a crRNA-specific reverse primer (Figure 1a, qPCR-Rev, shown in pink) complementary to a AsCas12a crRNA-scaffold and crRNA spacer thus allowing for amplification of the product reverse transcribed on the template of AsCas12a crRNA sequence. The similar RT and qPCR scheme for the amplification of crRNA-X4 is shown in the Supplementary Figure S1a.

**Figure 1.**
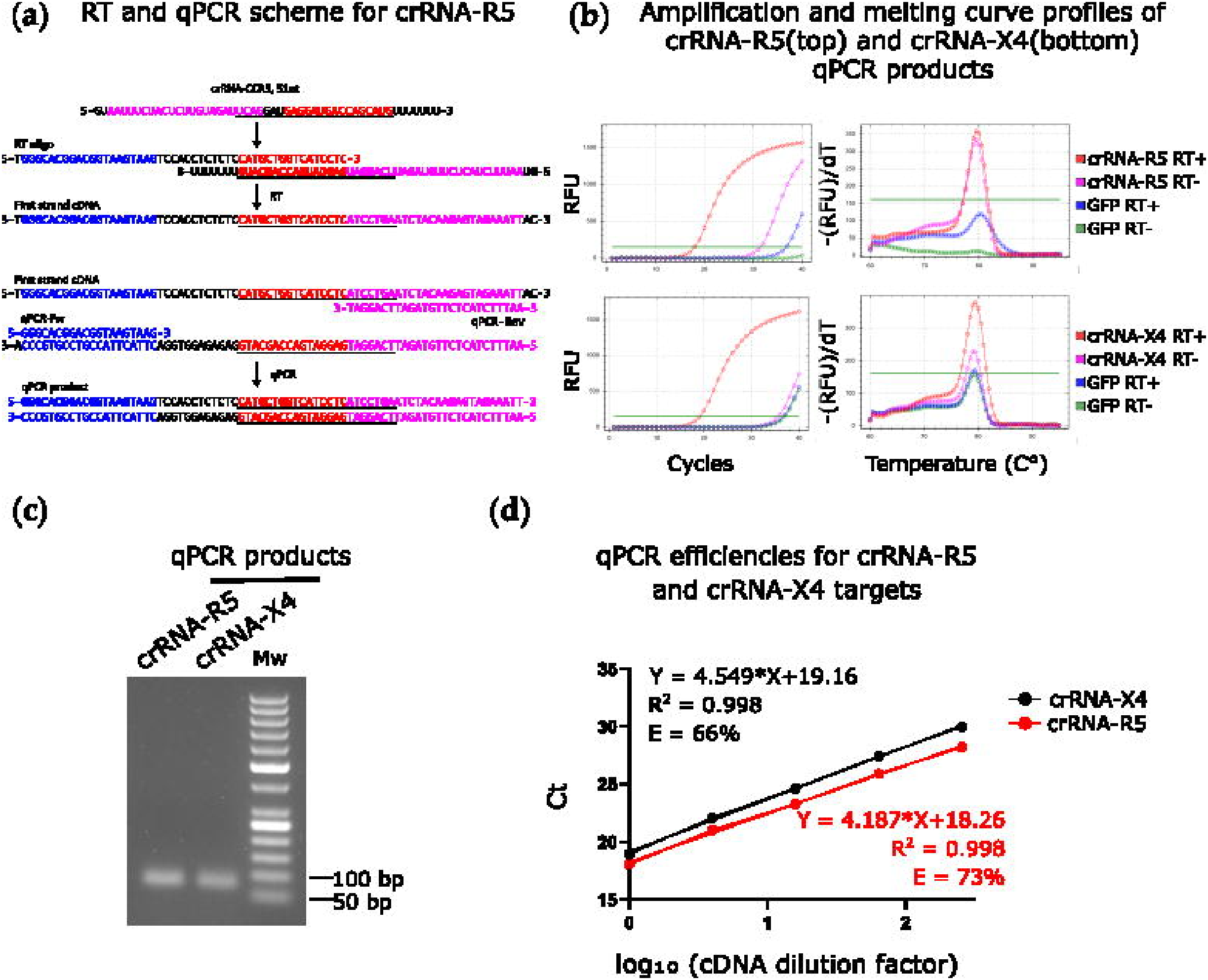
Specificity and efficiency of qPCR amplification of AsCas12a crRNA targeting *CCR5* and *CXCR4* genes in 293T cells. (a) Schematic diagram of crRNA-R5, reverse transcription, and qPCR. The region complementary to the reverse transcription primer is highlighted in red, qPCR primer sequences are marked in pink and blue. The spacer sequence is underlined. The diagram illustrates crRNA-R5 transcribed from the U6 promoter. (b) Amplification and melting curves for crRNA-R5 and crRNA-X4 using total RNA samples from 293T cells transfected with plasmids expressing GFP alone or GFP and crRNA. Colors indicate the RNA samples used for amplification: GFP – sample with GFP only, crRNA-R5/X4 – a sample with GFP and specific crRNA. RT+ and RT- indicate the presence or absence of MMLV reverse transcriptase during reverse transcription, respectively. (c) Electrophoresis of crRNA-R5 and crRNA-X4 qPCR products in a 2.1% TAE-agarose gel. Mw lane - O’GeneRuler 50 bp DNA Ladder (#SM1133, Thermo Scientific). (d) Linear regression and qPCR efficiency analysis of crRNA-R5 and crRNA-X4 specific primers. Standard curves were generated using a 4-fold serial dilution of total RNA from 293T cells transfected with the corresponding crRNAs. Linear regression equations, coefficients of determination (R^2^), and calculated amplification efficiencies (E) are displayed for both crRNA-R5 and crRNA-X4 primer sets.

To evaluate the performance of the proposed RT and qPCR design, we transfected 293T cells with either a negative control GFP-encoding plasmid alone or together with a plasmid expressing crRNA-X4 or crRNA-R5 under the control of the U6 promoter. Two days post-transfection, total RNA was isolated, and RT was performed using a crRNA specific primer. The resulting cDNA was diluted 5-fold and subjected to qPCR (Figure 1b). Noteworthy, amplification of the specific products was detected only in the RT (+) samples (Ct= 18.05±0.07 for crRNA-R5 and Ct=18.98±0.14 Ct for crRNA-X4, Figure 1b). In contrast, in the RT (-) samples PCR products with Ct values of 31 for crRNA-R5 and 35 for crRNA-X4 were detected, thus confirming the specific amplification of the RT (+) samples. In the RT (+) and RT (-) samples from the GFP-only negative control, all qPCR products were detected with Ct values beyond 35. To confirm the expected length of the targeted PCR products, they were analyzed by agarose gel electrophoresis (Figure 1c). The identity of the PCR products was verified by Sanger sequencing (Supplementary Figure S1b). In addition, using a serial dilution of cDNA from 293T cellular RNA samples containing crRNA-R5 and crRNA-X4, we evaluated the efficiency of the qPCR primers which was found to be 73% for crRNA-R5 and 66% for crRNA-X4 (Figure 1d).

We also evaluated an alternative RT strategy utilizing a stem-loop primer [20] (Supplementary Figure S1c). The stem-loop structure self-anneals into a stable hairpin and is expected to significantly enhance the specificity of the RT reaction. We experimentally validated this RT approach and found that it allows for specific amplification of the qPCR products since no amplification was detected in either the RT (-) samples or in GFP-transfected negative control samples (Supplementary Figure S1d). Nevertheless, amplification of the specific products for crRNA-R5 was detected with Ct values 20 ± 0.01 (Supplementary Figure S1d) that are approximately 2 cycles higher than those observed with the linear primer (Figure 1b). Moreover, the amplification efficiency of these stem-loop primers (64%) was lower than that of the linear ones (73%) (Supplementary Figure S1e). Hence, we further proceeded with the linear RT oligo as shown in Figure 1a.

Taken together these results indicate that the proposed RT and qPCR design allows for specific amplification of AsCas12a crRNAs expressed in mammalian cells under the control of the U6 promoter.

### 2.2 Amplification of crRNAs from AsCas12a NanoMEDIC VLPs

The efficiency of genome editing using VLPs is likely to depend on the sgRNA/crRNA levels packaged into VLPs. Therefore, next we evaluated the applicability of the RT/qPCR design for the detection of crRNA in the VLP preparations. Since the total amount of RNA in the VLP preparations is relatively low, the “HiPure Liquid RNA (miRNA) Kit” (Magen) was used to develop and validate an RNA extraction protocol using two-thirds of the supernatant harvested from a 10-cm Petri dish, allowing for the isolation of total 338 ± 89 ng of RNA.

To compare crRNA packaging into different VLP preparations, a reference RNA is required for normalization. In the pilot experiment we selected 5S rRNA since this endogenous short RNA is expected to non-specifically incorporate into VLPs and does not require the addition of any control RNA. Next, we produced AsCas12a VLPs with crRNA-X4 and crRNA-R5, extracted short RNA from VLP preparations and preformed RT and qPCR with the primers described above. Our RT/qPCR method is based on the usage of the crRNA-specific oligo for RT, and in order to reverse transcribe the 5S rRNA we used a random decamer primer (dN10). Therefore, we evaluated the efficiency of crRNA amplification when RNA from VLPs was transcribed with crRNA-specific primers only, with dN10 primers only or with the mixture of crRNA-specific primers and dN10 (Figure 2a).

**Figure 2.**
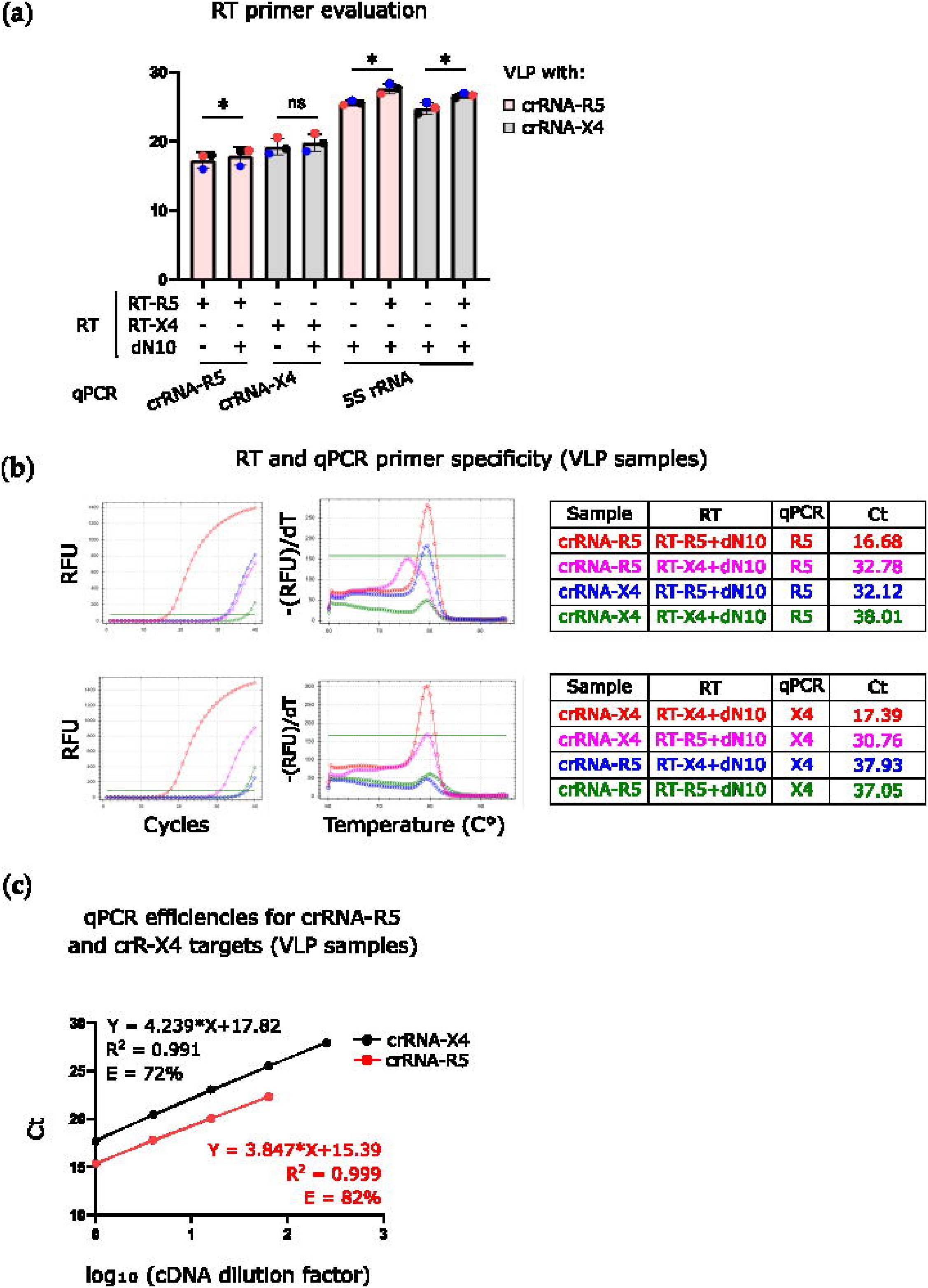
Optimization of reverse transcription and validation of primer specificity and amplification efficiency for individual crRNA-R5 and crRNA-X4 in NanoMEDIC VLPs FRB-AsCas12a. (a) Comparison of reverse transcription using a specific primer alone (RT-R5 or RT-X4), a random decamer primer (dN10) alone, or a mixture of specific and random primers in VLP samples containing crRNA-R5 and crRNA-X4. 5S rRNA was amplified to test the random primers. Data are presented as mean ± standard deviation (SD) from three independent biological replicates, each performed in three technical replicates. Individual data points from independent experiments are color-coded to show biological consistency across conditions. Pairwise statistical comparisons between two related groups (specific /dN10 versus mixture) were performed using a ratio paired *t*-test. *p*-values are categorized by significance thresholds as follows: (*) *p* < 0.05, (ns)—not significant. (b) Specificity assessment of the qPCR amplification reaction using cDNA obtained from RT with a specific (RT-R5 or RT-X4) and random (dN10) primers for crRNA-R5 and crRNA-X4 from VLPs. In the table, column named “qPCR” denotes a primer pair targeting a specific crRNA. Data from a representative experiment are shown. (c) Linear regression and qPCR efficiency analysis of crRNA-R5 and crRNA-X4 specific primers (cDNA from linear primer). Standard curves were generated using a 4-fold serial dilution of total RNA from VLPs with crRNA-R5 and crRNA-X4. For all figures detailing efficiency calculations, the linear regression equations, coefficients of determination (R²), and calculated amplification efficiencies (E) are displayed directly on the plots.

We found that Ct values for amplification of crRNA-R5 on a template of cDNA synthesized with the specific primer alone were 17.29 ± 1.15, whereas Ct values for the primer mixture were 17.89 ± 1.31. For crRNA-X4, cDNA generated with the specific primer alone resulted in 19.22 ± 1.19 Ct values, compared to Ct=19.79 ± 1.29 for the primer mixture. Consequently, the mean difference in Ct values between the specific primer alone and the primer mixture was 0.60 and 0.57 cycles for crRNA-R5 and crRNA-X4, respectively.

For crRNA-R5 VLPs, amplification of the 5S rRNA reference on the template of cDNA synthesized with the specific primer alone were 25.50 ± 0.30 cycles, while the primer mixture resulted in Ct=27.58 ± 0.72. Similarly, for with crRNA-X4 VLPs, 5S rRNA amplification shifted from 24.77 ± 0.83 with random primers alone to 26.59 ± 0.36 with the mixture. Thus, the mean difference between the random primers alone and the primer mixture for 5S rRNA was 2.08 cycles in the presence of crRNA-R5 and 1.82 cycles in the presence of crRNA-X4.

These results indicate that the usage of the specific and dN10 primer mixture for RT does not adversely affect the amplification of crRNA-specific products. At the same time, Ct values for the amplification of the 5S rRNA reference increased approximately for 2 cycles when primer mixture was used. We reasoned that such delay in amplification would not affect the utility of 5S rRNA for normalization of crRNA levels. Therefore, we chose the primer mixture approach for further experiments involving the 5S rRNA normalization strategy to prevent potential errors and variability associated with performing two separate RT reactions.

To evaluate the specificity of crRNA amplification, we performed RT using either target or non-target RT oligos (crRNA-X4 or crRNA-R5), followed by qPCR with target and non-target primers on both crRNA-R5 and crRNA-X4 samples (Figure 2b). As a result, efficient amplification of the specific qPCR product was detected only when RNA was reverse transcribed with crRNA-specific oligo and amplified with a pair of qPCR primers specific for the given crRNA. crRNA-R5 and crRNA-X4 were amplified with Ct=16.68 and Ct=17.39, respectively. qPCR products for other combinations of RT/qPCR oligos were detected with Ct values in the range of 30.76-38.01 indicating low-efficiency or non-specific amplification (Figure 2b).

In addition, for this primer-mix RT protocol, we calculated the crRNA amplification efficiency for RNA samples isolated from VLPs (Figure 2c) and found that it was slightly higher than that for crRNA from transfected cells, reaching 82% for crRNA-R5 and 72% for crRNA-X4. Due to the suboptimal amplification efficiency of these primers under given conditions, further quantification of the crRNA levels in VLPs was performed using the Pfaffl method [21] (see below).

Taken together, these results demonstrate that the AsCas12a crRNAs could be efficiently and specifically detected in the VLP samples using the proposed RT/qPCR design. Moreover, we found that RT with a mixture of a crRNA-specific primer with random decamer primers does adversely affect the results of crRNA amplification thus allowing for the normalization of crRNA levels in VLPs.

2.3 Evaluation of approaches for the normalization of VLP-packaged crRNA Unlike cellular RNA, there is no universally accepted reference RNA for normalizing the crRNA levels in VLPs. Therefore, next we compared three approaches for crRNA level normalization in VLPs using stochastically packaged 5S rRNA, an exogenously added spike-in RNA derived from a firefly luciferase cDNA and a lentiviral reporter sequence (Figure 3a).

**Figure 3.**
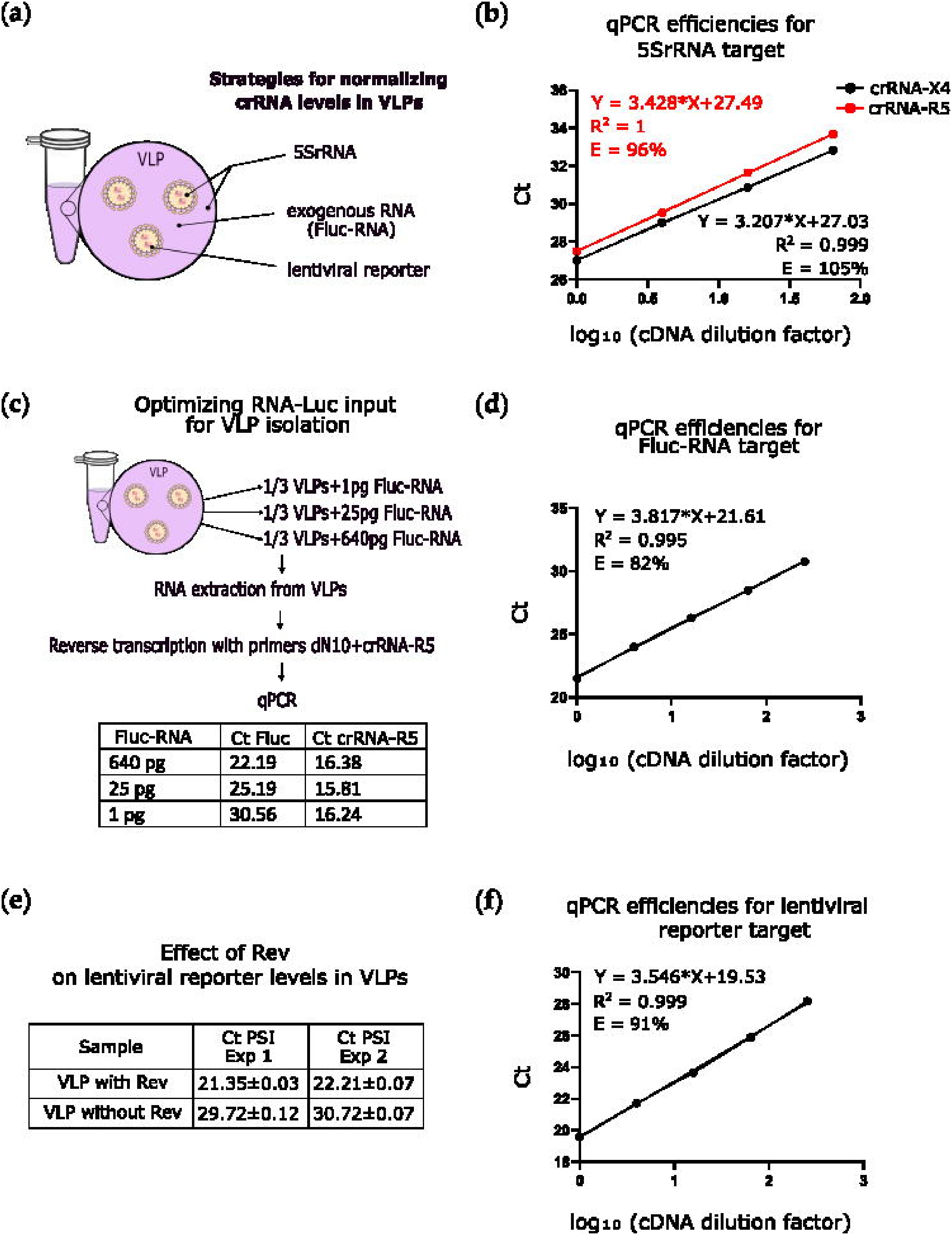
Normalization of VLP-packaged crRNA. (a) Strategies for crRNA normalization in VLPs. Short 5S rRNA is stochastically incorporated into VLPs. Exogenous firefly luciferase Fluc-RNA fragment is spiked into all VLP samples in equal amounts directly during the RNA extraction step. The lentiviral reporter is targeted into VLPs through the interaction of its Ψ-signal with Gag. (b) Linear regression and qPCR efficiency analysis of 5S rRNA specific primers. Standard curves were generated using a 4-fold serial dilution of total RNA from VLPs containing the corresponding crRNAs. (c) Dosage testing of the exogenous Fluc spike-in RNA for VLP extraction with the crRNA-R5. A single sample was divided into three aliquots, and 640, 25, or 1 picogram of Fluc-RNA was added prior to column-based RNA extraction. Following extraction, equal amounts of RNA were used for reverse transcription, and the results were analyzed by qPCR. (d) Linear regression and qPCR efficiency analysis of Fluc-RNA specific primers. Standard curves were generated using a 4-fold serial dilution of total RNA from VLPs with the crRNA-R5. (e) Evaluation of the lentiviral reporter qPCR amplification from VLPs using primers targeting the Ψ-element in the presence and absence of the Rev protein. (f) Linear regression and qPCR efficiency analysis of lentiviral specific primers (against Ψ-element). Standard curves were generated using a 4-fold serial dilution of total RNA from VLPs with the crRNA-R5. VLP produced with pUCHR-EBFP2 lentiviral reporter and Rev-coding plasmid. For all figures detailing efficiency calculations, the linear regression equations, coefficients of determination (R²), and calculated amplification efficiencies (*E*) are displayed directly on the plots.

Ribosomal 5S rRNA is highly abundant in producer cells and can be stochastically packaged into VLPs. With a length of 120–121 nucleotides, its small size allows it to readily enter the particles. Unlike crRNA, its amplification signal emerges at 26–27 Ct (Figure 3b). The primer efficiency for 5S rRNA in both VLP types containing crRNA-R5 and crRNA-X4 was found to be approximately 100% (Figure 3b).

The second normalization approach is based on the addition of a short exogenous spike-in RNA control. As a control template, we chose a firefly luciferase (FLuc) cDNA fragment since it is not present in mammalian cells and allows for selection of specific primers (Supplementary Figure S2a). Primers were designed for this fragment (all primer sequences are shown in Supplementary Table S2) and their amplification efficiency was initially validated using RNA isolated from cells transiently transfected with the FLuc plasmid, yielding an efficiency of 97% (Supplementary Figure S2b). Next, we produced 100 nt FLuc cDNA fragment with in vitro transcription and used it as a spike-in control RNA for the normalization (hereafter referred as Fluc-RNA). To optimize the Fluc-RNA concentration, a single VLP sample was split into three equal aliquots and supplemented with varying amounts of spike-in RNA (640, 25, and 1 pg) prior to total RNA isolation (Figure 3c). The subsequent qPCR analysis yielded Ct values of 22, 25, and 30, respectively, whereas the baseline crRNA signal appeared at approximately cycle 16. Given that even the highest Fluc-RNA input fell short of matching this high crRNA abundance, we theoretically calculated the dosage and selected 3000 pg of Fluc-RNA per sample for further validation. In three independent biological replicates, this optimized formulation showed well-matched signal levels, with a Ct of 22.28 ± 0.58 for crRNA and a Ct of 21.07 ± 3.51 for Fluc-RNA. When evaluating primer efficiency on this short RNA transcript, the efficiency was found to be 82% (Figure 3d).

The third normalization strategy was based on using a lentiviral reporter. This reporter can be specifically packaged into lentiviruses through the interactions of its Ψ-signal with the Gag NC domain [22], serving as one of the benchmark methods for lentiviral titration [23]. The NanoMEDIC assembly system also includes FKBP12-Gag, which can package the reporter into VLPs. However, this system lacks the Rev protein required for exporting the full-length reporter from the nucleus. To evaluate the effect of the Rev protein on reporter assembly and packaging, we produced VLPs with the lentiviral reporter both in the presence or absence of a Rev-encoding plasmid (Figure 3e). For reporter detection, we used primers targeting the Ψ-signal. The amplification efficiency for these reporter-specific primers was approximately 98% (Figure 3f).

In the presence of the Rev protein, the Ct values for reporter amplification were around 21–22 cycle, whereas replacing the Rev plasmid with pBluescript SKII empty plasmid significantly increased the Ct values up to 29–30. These results clearly indicate that lentiviral reporter packaging into VLPs requires the presence of Rev. Additionally, we transduced 293T/CD4/CCR5 cl19 cells with these VLPs and observed no significant difference in CCR5 knockout efficiency between VLPs produced with or without the Rev protein (Supplementary Figure S2c). Thus, the normalization approach with the lentiviral reporter could be applied to VLP samples.

Taken together, these results demonstrate that all three normalization methods are suitable for evaluating crRNA levels in VLPs, prompting us to proceed with their validation for crRNA-R5 in different VLP preparations.

### 2.4 Comparison of the crRNA-R5 levels in different AsCas12a VLP preparations using three normalization methods

Previously, we showed that the editing efficiency of the exogenous Venus and CCR5 genes using AsCas12a NanoMEDIC VLPs was 2- to 3-fold higher when crRNA was expressed under the control of the CMV promoter as compared with the U6 promoter [13]. Furthermore, using CMV-transcripts with crRNA arrays containing 3 or 6 repeats increased VLP editing activity at the endogenous CXCR4 gene 3-fold compared to single-spacer transcript [13]. We reasoned that the difference in the editing efficiency is due to the higher level of crRNA packaging into VLPs. Therefore, we used the developed qPCR quantification approach and three normalization methods to compare crRNA level across four different VLP types (Figure 4a).

**Figure 4.**
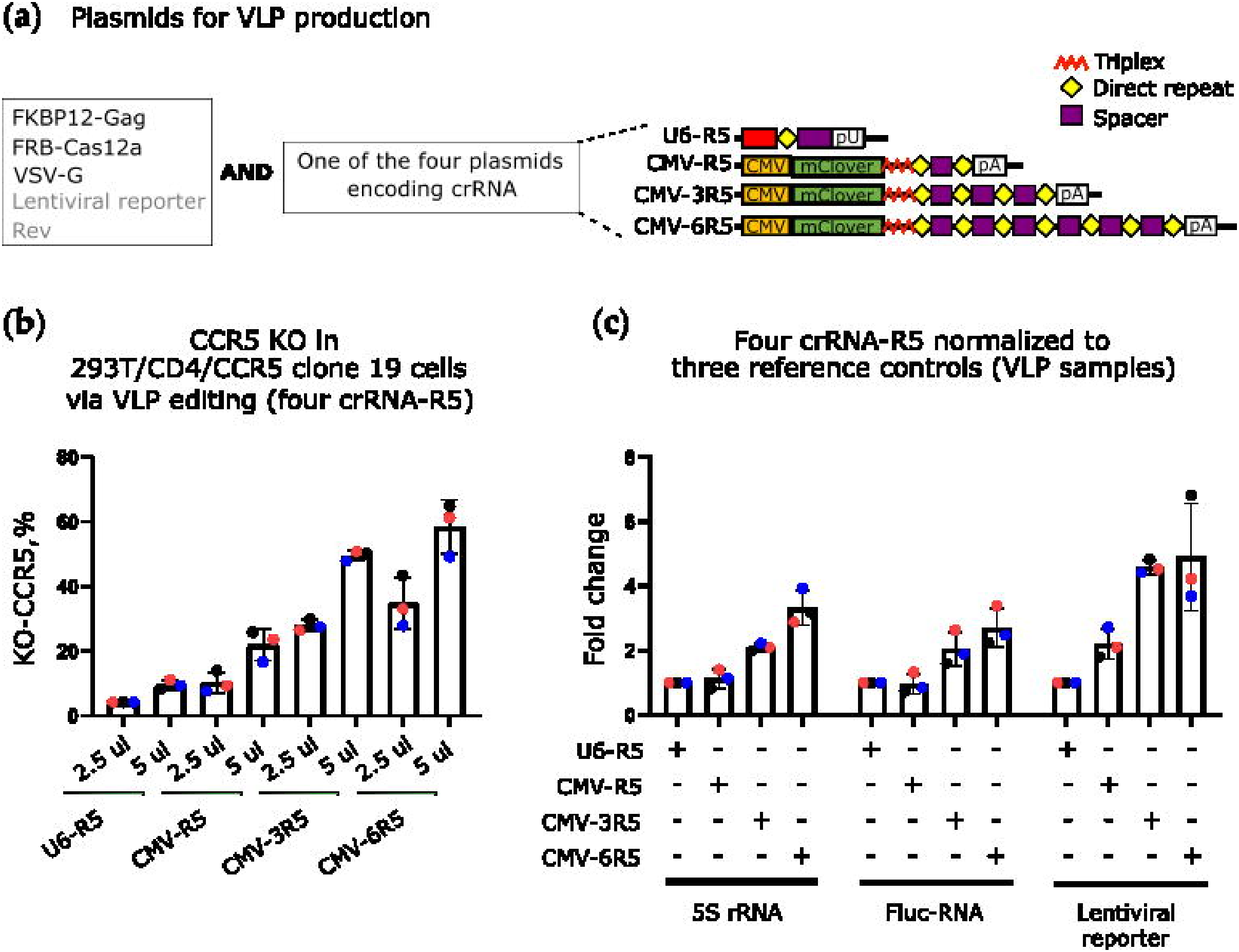
Evaluation and comparison of crRNA levels in four VLP types. (a) Schematic representation of plasmids used for VLP production. VLPs were produced by transient transfection of the plasmids shown in the left box and one of the crRNA plasmids from the right box. Four types of AsCas12a crRNA plasmids are as follows: pKS-U6-crRNA-CCR5 (U6-R5), pCMV-mClover-trpl-DR-cr1R5-DR (CMV-R5), pCMV-mClover-trpl-DR-cr3R5-DR (CMV-3R5), pCMV-mClover-trpl-DR-cr6R5-DR (CMV-6R5). (b) Knockout of the CCR5 gene in 293T/CD4/CCR5 clone 19 cells on day six post-transduction using the same AsCas12a-VLP preparation that were analyzed in panel (c). (c) Comparison of fold changes of crRNA-R5 in VLP samples produced from plasmids with Pol III (pU6-R5) and Pol II (pCMV) promoters, featuring a single spacer (CMV-R5), three spacers (CMV-3R5), or six spacers (CMV-6R5). Three normalization methods were used for comparison: by 5S rRNA, Fluc-RNA, and lentiviral reporter RNA (Ψ-signal). The U6-R5 sample was a control variant for normalization using Pfaffl method.

In the first type, the crRNA-R5 is expressed under the control of Pol III U6 promoter (U6-R5), while in the other VLP types, crRNA is expressed as a part of the Pol II transcript driven by the CMV promoter with one (CMV-1R5), three (CMV-3R5), or six spacers (CMV-6R5), respectively, as described earlier [13] (Figure 4a).

First, we evaluated the editing activity and found that VLPs produced with CMV-driven transcripts showed increased CCR5 knockout efficiency as compared to VLPs produced with U6-driven crRNA (2.4-fold increase for CMV-1R5 VLPs, 6-fold for CMV-3R5 and 7.3-fold for CMV-6R5) (Figure 4b).

Next, we evaluated crRNA levels in the VLP preparations using three normalization approaches (Figure 3a). The U6-R5 sample served as the reference control across all normalization methods. When normalized to 5S rRNA, the levels for CMV-1R5, CMV-3R5, and CMV-6R5 were 1.07±0.21, 2.52±0.72, and 3.33±0.53-fold higher than those for U6-R5, respectively (Figure 4c). For Fluc-RNA normalization, CMV-1R5, CMV-3R5, and CMV-6R5 level as compared to U5-R5 VLPs were 0.97±0.31, 2.05±0.52, and 2.71±0.6-fold, respectively. Under lentiviral reporter normalization, CMV-1R5, CMV-3R5, and CMV-6R5 were 2.21±0.46, 4.59±0.21, and 4.9±1.67-fold higher than U6-R5, respectively. Additionally, averaging the normalization data from three methods showed that CMV-1R5, CMV-3R5, and CMV-6R5 levels were 1.44, 2.91, and 3.65-fold higher than U6-R5, respectively.

To apply statistical tests for comparison of different VLP variants, the fold change data were log_2_-transformed prior to data analysis (Supplementary Figure S3a). The U6-R5 sample served as the reference control (with all its values inherently becoming 0 after log transformation). For all normalization methods, we found that crRNA levels in CMV-6R5 samples were significantly higher than that in the U6-R5 samples (Supplementary Figure S3a). For CMV-3R5 samples a significant difference between U6-R5 was detected when normalizing against 5S rRNA and the lentiviral reporter, while the significant difference between U6-R5 and CMV-R5 was revealed only after normalization to the lentiviral reporter.

Taken together, while endogenous 5S rRNA and exogenous FLuc-RNA spike-in methods successfully demonstrated the overall trend, the highest consistency with the editing outcomes was observed when using the lentiviral reporter.

### 2.5 Comparison of crRNA levels in 293T cells in the presence and absence of AsCas12a protein

Guide RNA stability relies heavily on the presence of its cognate effector protein, as sgRNAs rapidly degraded in the absence of Cas9 [24]. However, comparable data for Cas12a remain scarce. Therefore, we applied our crRNA quantification approach to investigate the effect of AsCas12a on intracellular crRNA abundance. 293T cells were transiently transfected with either crRNA and a control GFP-encoding plasmid or crRNA and an AsCas12a-encoding plasmid. For reliable comparison of the samples, we recalculated the qPCR efficiencies for crRNA-R5, crRNA-X4, and 5S rRNA primers since previously (Figure 1) the efficiency values were determined using cDNA obtained with the specific primer alone, whereas reverse transcription in this experiment was performed using the primer mixture (specific primer and random primer) (Supplementary Figure S4a, b). These reaction efficiency values were subsequently used to compare the samples using the efficiency-corrected Pfaffl method [21].

Results of the qPCR analysis showed a dramatic increase in both crRNA-R5 and crRNA-X4 levels in the presence of AsCas12a. Specifically, we observed 228-fold and 40-fold increases for crRNA-R5 and crRNA-X4, respectively, as compared to GFP-transfected cells (Figure 5a, b). Statistical analysis of the log₂-transformed fold changes (Supplementary Figure S4c, d) revealed significant differences for both crRNAs. These results clearly demonstrate the validity of our RT/qPCR approach for quantification of crRNA levels in cells and in VLPs. As expected, we confirmed that the level of crRNA is substantially higher in presence of AsCas12a indirectly indicating that nuclease protects crRNA from degradation in cells.

**Figure 5.**
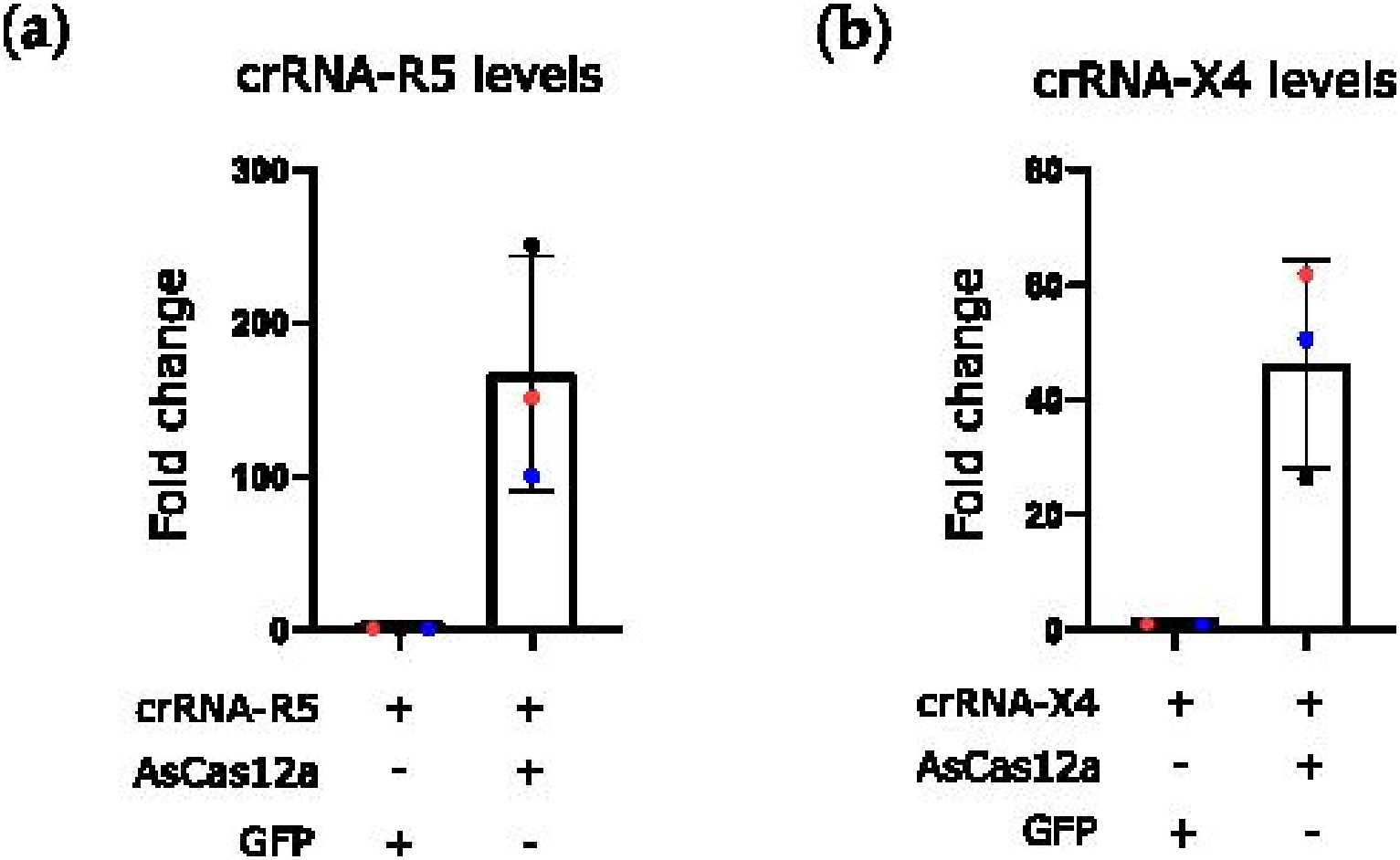
Analysis of crRNA levels in HEK293T cells in the presence or absence of AsCas12a nuclease. (a, b) Comparison of fold-change crRNA-R5 (a) and crRNA-X4 (b) with or without AsCas12a in 293T cells. Cells were transiently transfected with plasmids expressing the respective crRNA (crRNA-R5 or crRNA-X4) together with plasmids expressing AsCas12a or GFP.

## 3. Discussion

Here, we present the RT-qPCR-based method for quantification of AsCas12a crRNA levels both in cells and VLPs. Due to the small size of the AsCas12a crRNA (approximately 42–44 nt), direct quantification of the guide RNAs is not possible. Therefore, a long linear primer is required to extend the cDNA molecule and the subsequent PCR product. A similar approach to evaluate crRNA abundance was previously undertaken by another research group, where reverse transcription with stem-loop primers was utilized to detect a cleaved crRNA fragment for determining AsCas12a RNP quantities [25]. Both linear and stem-loop primer approaches are widely adopted for the detection of microRNAs, which are approximately 20 nt in length [19,26]. In the present study, we designed the reverse transcription primer based on a sequence configuration from Zhang et al. [19]. The sequence of this linear primer incorporates the original fragment from the referenced study along with a sequence complementary to the spacer region of the crRNA (Figure 1a, Supplementary Figure S1a). Despite the suboptimal reaction efficiency (Figure 1d, Supplementary Figure S1f), these primers exhibited high specificity and did not yield non-specific amplification products in the RT (−) negative controls (Figure 1b, f). In scientific literature evaluating Cas9 sgRNA, reverse transcription has been performed using a single specific primer [27], random primers [28], or a mixture of both [29], while the short length of AsCas12a crRNA rules out using random primers alone. Initially, we performed reverse transcription using exclusively a specific primer (Figure 1b). However, this single-primer approach does not allow for the detection of other RNA targets required for normalization, including those within VLPs. To determine whether specific reverse transcription primer could be co-administered with random primers to amplify cDNA, we evaluated the reaction specificity using a primer mixture containing both specific and random primers (Figure 1e). Using this primer mixture delayed Ct values for crRNA-R5 and crRNA-X4 by an average of 0.6 cycles compared to specific primers alone. Similarly, 5S rRNA detection was delayed by an average of 2 cycles compared to random primers alone. We hypothesize that this Ct shift is caused by random primers annealing to the long linear reverse primer, due to the DNA-dependent DNA polymerase activity of M-MLV reverse transcriptase [30]. Beyond guide RNA detection, the published data also supports combining two specific primers alongside the random and specific combination [28].

One of the key parameters in VLP characterization is the quantity of guide RNA packaged within the particles. To evaluate this parameter, a range of methods can be employed, including Northern blotting, RT-qPCR, and others. In a 2019 study, the packaging of SpCas9 sgRNA within the Nanoblades assembly system was assessed using Northern blot analysis, which demonstrated that sgRNA incorporation into VLPs depends on the presence of the Gag-Cas9 fusion protein [31]. However, the majority of research in this field focuses on sgRNA quantification via RT-qPCR [16,17,29]. These studies focus on optimizing or comparing various components within VLP systems which requires reliable methods for normalizing the quantity of guide RNAs.

Among the available normalization approaches, three main strategies can be distinguished: (1) normalization to a specific VLP protein, (2) normalization using an exogenous or internal control, and (3) normalization to stochastically packaged RNA within the VLPs. The first strategy is exemplified by a series of studies from Baisong Lu’s group, where the packaging of Cas9 sgRNA was evaluated via RT-qPCR, while particle normalization was performed using an ELISA for the p24 protein [29,32,33]. Similarly, in studies by David R. Liu’s group, normalization was carried out via ELISA for the p30 protein, a component of the Gag polyprotein from Murine Leukemia Virus or the Moloney murine leukemia virus retrovirus [16,27,34]. These normalization methods have also been adopted by other research groups [35,36]. However, such an approach may not fully account for the technical variability introduced during subsequent sample preparation steps, particularly during RNA isolation. Furthermore, the quantified p24 protein pool typically includes a variable amount of free p24 and p24 originating from non-functional vector particles, which can compromise the accuracy of particle normalization [37].

The second normalization approach comprises strategies such as the one described by Galla’s research group, where the authors utilized a supernatant containing Cre recombinase mRNA as a spike-in control introduced during VLP RNA extraction [38].

Third, in addition to studies employing particle normalization based on Gag protein levels or negative control variants, some research relies on RNA that is passively packaged into VLPs for normalization. For instance, in an earlier study by Galla’s group, beta-actin cDNA and a conserved intron of the polypyrimidine tract binding protein were used as reference controls [17].

Distinct from these three approaches is the 2024 study by Hamilton et al., which investigated the specificity of gRNA packaging [39]. To achieve this, the authors engineered control VLPs containing Cre recombinase instead of a Cas protein, rendering them incapable of actively recruiting the sgRNA. In these control particles, the sgRNA was encapsulated passively. Notably, compared to the Cre-containing controls, the amount of sgRNA in Cas9-bearing particles was 330-fold higher. The challenge of RNA normalization within particles has also long been faced by researchers studying EV and exosomes. In that field, a wide variety of normalization methods are similarly deployed, ranging from direct particle counting via nanoparticle tracking analysis [40] to targeting reference genes [41] (such as GAPDH [42]) or using exogenous spike-in RNA controls [43].

In this study we chose three RNA molecules as reference genes: 5S rRNA, spiked-in Fluc-RNA, and a lentiviral reporter thus using stochastically packaged, exogenously added, or specifically incorporated RNA.

The choice of a stochastically packaged RNA molecule was dictated by the data on RNA content of retroviruses and extracellular vesicles. Retroviruses have long been known to incorporate cellular RNAs, particularly small RNAs, into viral particles [44,45]. These include Y1 RNA, Y3 RNA, B1 RNA, 5S rRNA, U6 snRNA, 7SL RNA, and tRNALys3 [45–47]. Among these options, we selected 5S rRNA, as it frequently serves as a normalizer for small RNA levels in whole samples or exosomes [48,49], and it is present in retroviral particles in quantities detectable by qPCR [47]. Notably, not all of the aforementioned RNAs are packaged stochastically. For instance, 7SL RNA is packaged into HIV-1 through a specific interaction with Gag (NC domain) [47]. An even more specific packaging mechanism is observed for tRNALys3, which is utilized by HIV-1 as a primer for reverse transcription of genomic RNA [46]. It is packaged in a complex with lysyl-tRNA synthetase, which interacts with Gag (CA domain) via protein-protein interactions and is thus recruited into the particle [50]. Due to these specific interactions, these RNAs can be abundant in Gag-containing particles, making them excellent candidates for reference genes that could be validated in further experiments

Our second normalization method involves spike-in exogenous RNA, which was added during the RNA extraction stage. Exogenous RNA is intended to address the instability of reference genes [51], as well as their absence in the “classical” sense within serum samples or EVs [52–54]. Either individual RNAs [55] or total RNA from organisms of a different origin [51,56] can serve as spike-in controls. As an alternative to introducing exogenous RNA, Geeurickx et al. demonstrated the benefits of employing Gag-based recombinant EVs that carry EGFP mRNA as an internal normalizer [54]. For this study, we selected primers for the firefly luciferase gene, transcribed a short fragment of the gene in vitro, and added it during the RNA extraction stage from VLPs.

The third normalization method in our study involved introducing a lentiviral reporter alongside the Rev protein during VLP production to quantify the particles, similarly to the approach used for lentiviruses [23]. During viral assembly, reporter packaging occurs via the interaction between Gag (NC domain) and the Ψ-signal within the reporter RNA [22]. The FKBP12-Gag variant of the NanoMEDIC system also contains the necessary components for interacting with the reporter [12]. When we initially performed this experiment by adding the reporter alone, we observed that the Ct values for the lentiviral reporter were very close to those of the cDNA obtained without reverse transcriptase (data not shown). Such low signal levels are attributed to the absence of the Rev protein, which is required for the nuclear export of the reporter [57]. In the presence of the reporter with the simultaneous addition of the Rev protein, the reporter level was 8 cycles lower (i.e., higher expression/abundance) than when the Rev plasmid was replaced with an empty plasmid (Figure 2e). Since quantifying lentiviruses via qPCR is a widely applied method for lentiviral titration, the primer efficiency for these targets proved to be high (Figure 2f). A limitation of this normalization approach, specifically for NanoMEDIC VLPs, is the requirement to co-express additional components – not only the lentiviral reporter RNA, but also the Rev protein. Consequently, while this strategy is well-suited for comparative optimization of different VLP designs, it is unsuitable for characterizing final preclinical preparations, which must remain free of such extraneous elements.

Having established the reference genes for VLP normalization, we next compared the abundance of the four crRNA configurations previously described [13] within VLPs, using the three distinct reference systems for normalization. Across all reference types, a consistent general trend emerged: an increase in the number of arrayed spacers correlated with elevated crRNA levels (Figure 3c, Supplementary Figure S3c,d) and a concomitant rise in the editing efficiency of these VLPs (Figure 3d, Supplementary Figure S3e,f). However, when normalizing to 5S rRNA or Fluc-RNA, these differences were more attenuated, or altogether absent when comparing the CMV-R5 and U6-R5 samples (Figure 3c, Supplementary Figure S3c). In contrast, lentiviral reporter-based normalization revealed that the crRNA level in the CMV-R5 group was 2.2-fold higher than in the U6-R5 group (Figure 3c). This finding aligns closely with the functional editing data, where VLPs carrying CMV-R5 were 2.4-fold more efficient than those utilizing the U6-R5 guide (Figure 3d). These results strongly support the hypothesis proposed in our previous study, suggesting that crRNAs expressed from Pol II promoters remain more accessible for encapsulation into VLPs than U6-driven (Pol III) guides, which largely reside in the nucleus [13]. Indeed, literal support for this spatial partitioning can be found in the literature, where FISH-based imaging demonstrated that Pol III-expressed crRNAs (specifically for Cas13a) preferentially localize to the nucleus, whereas Pol II transcripts translocate to the cytoplasm [58].

Next, we compared the cellular levels of AsCas12a crRNAs and validated our optimized reverse transcription and qPCR pipeline in practice. Several studies have documented the mutual stabilization between Cas nucleases and their guide RNAs. Specifically, Ma and co-workers utilized microscopy, FACS, and real-time PCR to demonstrate that Cas9 guide RNAs are highly unstable in the absence of the nuclease [24]. Consistently, Hendel and colleagues obtained indirect evidence of this phenomenon by evaluating indel frequencies after delivering synthetic sgRNAs to cells either simultaneously with or prior to SpCas9 mRNA expression [59]. In this study, we directly quantified how the presence of Cas12a affects the intracellular abundance of two distinct crRNAs using real-time PCR (Figure 3a, b). Similar to the trends observed for Cas9, Cas12a shields the crRNA from degradation and stabilizes its intracellular persistence. Our method expands the existing analytical toolkit for Cas12a crRNA quantification. Previously, the earliest efforts to detect Cas12a crRNA were performed in experimental studies focusing on crRNA modifications [60] or the evaluation of its expression levels [61], primarily employing Northern blot analysis. To evaluate multiplex genome editing, next-generation sequencing (NGS) has been successfully employed to directly assess the abundance of processed Cas12a crRNAs targeting various genomic loci [5,62].

In summary, we developed a quantitative RT-qPCR assay for the detection of AsCas12a crRNA and validated it using two distinct guide variants (crRNA-R5 and crRNA-X4) by demonstrated that crRNA abundance is markedly elevated in the presence of the AsCas12a nuclease. To adapt this workflow for VLPs, we established and verified the amplification efficiencies of three normalization references: endogenous 5S rRNA, spiked-in Fluc-RNA, and a lentiviral reporter. Applying these three strategies to compare four crRNA expression constructs in VLPs revealed that normalization against the lentiviral reporter correlated most closely with functional gene-editing outcomes. Moving forward, this platform can be combined with physical particle quantification methods to systematically benchmark diverse VLP designs.

## 4. Materials and Methods

### 4.1 Сell culture

Human embryonic kidney 293T cells (HEK 293T; NIH AIDS Research and Reference Reagent Program, hereinafter referred to as 293T), the derivative line 293T/CD4/CCR5 clone 19, and Jurkat cells were cultured in DMEM/F12 medium supplemented with 10% FCS (F800821, Globe Kang), 40 μg/mL gentamicin (A011p, PanEco), and 2 mM glutamine (F032, PanEco) at 37°C and 5% CO₂.

### 4.2 Plasmids and Cloning

The guide RNAs, oligonucleotides, and plasmids utilized in this study are listed in Supplementary Tables 1, 2, and 3, respectively. All restriction and modifying enzymes were purchased from SibEnzyme (Novosibirsk, Russia). Oligonucleotides were synthesized and all plasmid nucleotide sequences were verified via Sanger sequencing by Evrogen (Moscow, Russia). Plasmid DNA was extracted using the Plasmid Midiprep 2.0 kit (#BC124, Evrogen), and DNA fragments were isolated from agarose gels using the Cleanup S-Cap kit (#BC041L, Evrogen). Additional cloning details are available upon request.

The pJRH-FRB-AsCas12a plasmid was generated by cloning an FRB fragment from pHLS-EF1a-FRB-SpCas9-A (#138477, Addgene, [12]) into pJRH-Gag-3xNES-AsCas12a plasmid in place of the Gag-3xNES fragment.

The EBFP2 coding sequence was amplified by PCR from the pX330-gR-Cas9-T2A-BFP (Addgene #64323) plasmid using Pfu DNA polymerase (SibEnzyme, E363, 5000 U/mL), the 5’EcoRI-Kozak-EBFP2 forward primer and the 3’PspXI-EBFP2 reverse primer. The PCR product was cloned into the pJET vector (from CloneJET PCR Cloning Kit; #K1231, Thermo Fisher Scientific, USA) and verified by Sanger sequencing. To generate the final construct, both the pJET-EBFP2 plasmid and the destination pUCHR-GFPt (Supplementary Table S3) vector were digested with EcoRI and PspXI. The linearized pUCHR backbone was dephosphorylated with shrimp alkaline phosphatase (SibEnzyme, E365, 5000 U/mL) and ligated with the purified EBFP2 fragment to yield the final pUCHR-EBFP2 transfer vector.

### 4.3 Transfection

To evaluate primer efficiency and assess the effect of the AsCas12a protein on guide RNA stability, 293T cells were seeded at a density of 0.2 × 10⁶ cells/well in 12-well plates in 1 mL of culture medium. The following day, cells were transfected with 0.375 μg of pCMV-AsCas12a and 0.125 μg of a U6-driven plasmid expressing either CCR5- or CXCR4-targeting crRNA using 1 μL of GenJect39 (Molecta, Moscow, Russia) in Opti-MEM medium (#31985070, Thermo Fisher Scientific, Waltham, MA, USA) according to the manufacturer’s protocol. Control transfections included 0.125 μg of the U6-crRNA plasmid combined with 0.375 μg of pLENG-CMV-GFP, as well as 0.5 μg of pLENG-CMV-GFP alone. The culture medium was replaced with fresh medium 4 hours post-transfection. Total RNA was extracted from the cells on the second day after transfection. Transfection with the pGL3-SV40(#212939 Addgene) plasmid was carried out in an identical manner.

### 4.4 VLP Production

293T cells were seeded at a density of 3.2 × 10⁶ or 1.2 × 10⁶ cells per 90 mm or 50 mm culture dishes in 10 or 5 mL of culture medium, respectively. The following day, cells were transfected using GenJect39 (Molecta, Moscow, Russia) at a 1:2 ratio (μg DNA to μL GenJect39) in Opti-MEM medium (#31985070, Thermo Fisher Scientific, Waltham, MA, USA). For VLP production without a reporter plasmid, 4 and 2 μg of total DNA were used for 90mm and 50mm culture dishes, respectively. For reporter-containing VLP experiments, only 50mm culture dishes were utilized with 4 μg of total DNA, which included 2 μg of the reporter plasmid pUCHR-EBFP2. The DNA mass ratio used for transfection was 4.1:1:5.9:10 for pHLS-FKBP12-Gag (Addgene #138476, [12]), pCMV-VSVG (Addgene #8454, [63]), pJRH-FRB-AsCas12a, and the crRNA-expressing plasmid.

Specifically, for a 50mm culture dish, the transfection mixture contained 0.39 μg pHLS-FKBP12-Gag, 0.095 μg pCMV-VSVG, and 0.562 μg pJRH-FRB-AsCas12a. The amount of U6-driven crRNA plasmid was equimolar (in femtomoles) to the CMV-driven plasmid, yielding 0.952 μg pKS-U6-crRNA-CCR5(U6-R5) (575.8 fmol) and 1.272 μg (575.8 fmol) for pCMV-mClover-trpl DR-cr1R5-DR(CMV-R5), pCMV-mClover-trpl DR-cr3R5-DR (CMV-3R5), and pCMV-mClover-trpl DR-cr6R5-DR (CMV-6R5). For reporter-bearing VLPs, 2 μg of the pUCHR-EBFP plasmid and 95 ng of the pRSV-Rev plasmid (#12253 Addgene [64]) (or pBluescript KS (+) for comparsion Rev+/− experiments) were also added to the transfection mixture. For a 90mm culture dishes, the mixture contained 0.781 μg pHLS-FKBP12-Gag, 0.19 μg pCMV-VSVG, 1.12 μg pJRH-FRB-AsCas12a, and either 1.905 μg of the U6-driven crRNA plasmid or 2.545 μg of the CMV-driven plasmid.

At 4 hours post-transfection, the medium was replaced with fresh culture medium supplemented with 300 nM AP21967 (#635055, Takara Bio Inc., Kusatsu, Shiga, Japan). At 48 hours post-transfection, the supernatant was collected, centrifuged at 350× g for 5 minutes, and filtered through a 0.45 μm PVDF filter (#FPV403025, Guangzhou Jet Bio-Filtration Co., Ltd., Guangzhou, China). The filtrate was aliquoted into 1.5-mL tubes and centrifuged at 21,000× g for 2.5 hours at 4°C. The supernatant was discarded, and the VLP pellets were resuspended in Opti-MEM to a final volume of 180 μL (for 90mm dishes) or 90 μL (for 50mm dishes), achieving an approximate 50-fold concentration. The VLPs were then treated with DNase I (#M0303S, New England Biolabs, Ipswich, MA, USA) in 1× DNase I buffer and incubated at 37°C for 10 minutes. For 90 mm culture dishes (200 μL total VLP volume), 120 μL was used for RNA extraction, while the remaining 80 μL was allocated for transduction. For 50 mm dishes (100 μL total volume), 90 μL was used for RNA extraction and 10 μL was used for transduction. Finally, VLPs were aliquoted and stored at −70°C.

### 4.5 Transduction

For transduction, 293T/CD4/CCR5 clone 19 cells (for CCR5 gene editing) or Jurkat cells (for CXCR4 gene editing) were harvested at a density of 45,000 cells per sample. The cells were centrifuged and resuspended in Opti-MEM, after which VLPs were added to a final volume of 90 μL and the mixture was thoroughly pipetted. The cell-VLP suspension was then seeded into a 96-well plate. At 4 hours post-transduction, 110 μL of fresh culture medium was added to each well. The cells were cultured for 6 days prior to analysis via flow cytometry.

### 4.6 Flow сytometry

To evaluate CXCR4 editing, Jurkat cells were stained with a PE-conjugated mouse anti-human CXCR4 monoclonal antibody (1:100; #E-AB-F1157D, Elabscience, Houston, TX, USA) in PBS at 4°C for 30 minutes, followed by two washes with PBS. For CCR5 editing assessment, 293T/CD4/CCR5 clone 19 cells were incubated with a primary mouse anti-human CCR5 monoclonal antibody (1:200; #555991, BD Biosciences, Franklin Lakes, NJ, USA) under the same conditions. After washing twice with PBS, these cells were stained with an Alexa Fluor 647-conjugated goat anti-mouse secondary antibody (1:300; #A21235, Thermo Fisher Scientific, Waltham, MA, USA) for 30 minutes at 4°C and washed again twice with PBS. Knockout efficiency for all samples was analyzed using a CytoFLEX S flow cytometer, and data were processed using CytExpert 2.0 software (both from Beckman-Coulter, Brea, CA, USA).

### 4.7 RNA isolation

Total RNA from cells was extracted using the ExtractRNA reagent (#BC032, Evrogen, Moscow, Russia) according to the manufacturer’s protocol for adherent cultures. Following isolation, the RNA was treated with DNase E (#EK007S, Evrogen) to remove residual genomic DNA. The resulting RNA was resuspended in Milli-Q water and stored at −70°C.

For VLP samples, RNA was isolated using the HiPure Liquid RNA (miRNA) Kit (#R416302, Magen, Guangdong, China) combined with the DNase Set (#C12133, Magen) for on-column DNase I digestion. The RNA was eluted in 30 μL of Milli-Q water and stored at −70°C. For VLP normalization using exogenous firefly luciferase Fluc-RNA, 3000 pg of Fluc-RNA was spiked equally into each sample directly during the VLP lysis step.

### 4.8 In Vitro Transcription of the Spike-In Control and RNA Purification

Short control RNA fragment of Firefly luciferase cDNA (100 nt) was generated by in vitro transcription (IVT) using HiScribe ® T7 High Yield RNA synthesis Kit (NEB, #E2040S) according to manufacturer’s recommendations. Briefly, DNA template for IVT was generated by PCR with T7-Fluc-For 5-TGTAATACGACTCACTATAGGGAAAAAGTTGCGCGGAGGA-3 and T7-Fluc-Rev CCTTTATGAGGATCTCTCTG-3 primers using PrimeSTAR® HS Premix PCR mix (Takara, #R040A) and pGL3-Basic (Promega) plasmid as a template. PCR product was purified using MinElute® Reaction Cleanup Kit (Qiagen, #28204) and used as a template in a 20 μl IVT reaction that was carried out for 5 hrs at +37°C. DNA template was digested by adding 1 μl of Turbo DNase ® (2 U/ μl Ambion, #AM2238) to IVT reaction and incubating at 37°C for 20 min. Next, in vitro transcribed short RNA was purified using miRNasy® mini kit (Qiagen, #217004), eluted with RNase-free water and stored at −80°C in aliquotes.

### 4.9 Reverse Transcription

For cellular RNA reverse transcription, the reaction mixture (8 μL) contained 0.5 μg of total RNA, 0.5 μL (20 pmol) of a specific RT primer (RT-CCR5#2 for crRNA-R5 and RT-CXCR4#3 for crRNA-X4) (40 μM), 2 μL (40 pmol) of random decamers dN10 (20 μM) (#SB002, Evrogen), and Milli-Q water. The mixture was incubated at 70°C for 5 minutes and immediately transferred to ice. Subsequently, 12 μL of a reverse transcription master mix was added, which consisted of 2 μL of 10× MMLV buffer, 8 μL of dNTPs (2.5 mM each; #N026, SibEnzyme, Novosibirsk, Russia), 0.4 μL of DTT (0.1 M), 0.5 μL of M-MuLV Reverse Transcriptase (RNase H−; #E317, SibEnzyme), and Milli-Q water. For reverse transcription using the specific primer alone, the incubation profile was 42°C for 1 hour, followed by 70°C for 10 minutes. For the specific and random primer mixture, the conditions were 25°C for 10 minutes, 42°C for 1 hour, and 70°C for 10 minutes. The resulting cDNA was diluted 5-fold with Milli-Q water and stored at −20°C.

For VLP-derived RNA reverse transcription, the initial 8-μL mixture contained 20 ng of RNA, 0.6 μL (6 pmol) of a specific RT primer (10 μM), 1 μL (20 pmol) of random decamers dN10 (20 μM), and Milli-Q water. After incubation at 70°C for 5 minutes, 12 μL of the master mix was added. The composition of this mix was identical to the cellular RNA protocol, except that the volume of M-MuLV Reverse Transcriptase (RNase H−) was reduced to 0.25 μL. The final cDNA was diluted 2-fold with Milli-Q water and stored at −20°C.

### 4.10 Quantitative PCR (qPCR)

The qPCR amplification mixture (20 μL) contained 2 μL of cDNA template, 1 μL each of the forward and reverse primers (4 μM), 4 μL of 5× qPCRmix-HS SYBR (#PK147L, Evrogen, Moscow, Russia), and Milli-Q water. For cellular RNA-derived samples, all qPCR detections were performed using undiluted cDNA. For VLP samples, undiluted cDNA was used exclusively for 5S rRNA amplification, whereas cDNA was diluted 16-fold prior to the reaction for the detection of crRNA, Fluc spike-in RNA, and lentiviral reporter RNA. The following primers were used for gene amplification: crRNA-R5 (5’Universal-rev and 3’crRNACCR5#2-long), crRNA-X4 (5’Universal-rev and 3’crRNACXCR4#3-long), crRNA-R5 (with stem-loop primer; qPCR-SL-rev and 3’crRNACCR5#2-long), 5S rRNA (5S-rRNA-fw, 5S-rRNA-rev), Fluc-RNA (Fluc-for and Fluc-rev), lentiviral reporter (PSI-Fw and PSI-Rv). All primer sequences are provided in Table S2

The thermocycling profile was as follows: an initial denaturation step at 95°C for 5 minutes (1 cycle); followed by 40 cycles of denaturation at 95°C for 15 seconds, annealing at 60°C for 15 seconds, and extension at 72°C for 15 seconds with plate reading. A melting curve analysis was performed from 60°C to 95°C with an increment of 0.5°C per 0.05 seconds. All reactions were performed using a CFX96 Touch Real-Time PCR Detection System (Bio-Rad Laboratories, Hercules, CA, USA).

To determine amplification efficiencies, standard curves were generated using a 4-fold serial dilution series of cDNA. The slope, coefficient of determination (R^2^), and amplification efficiency (E) were calculated for each primer pair. Efficiency values were subsequently used for efficiency-corrected relative quantification according to the Pfaffl method [21].

### 4.11 Statistical Analysis

Data presented as mean ± standard deviation (SD) from at least three independent biological replicates (excluding Supplementary Figure S2c) were analyzed in GraphPad Prism 8.0.1 Software (Boston, MA, USA). In all graphical representations, individual data points from independent experiments are color-coded to show biological consistency across conditions.

For statistical analysis of qPCR data from cell lines and VLP samples, the fold change values obtained by the Pfaffl method [21] were log_2_-transformed. To evaluate gene expression changes in 293T cells, a two-tailed one-sample t-test was performed against a hypothetical value of 0 (representing the control group). For multiple comparisons of VLP samples featuring various spacer lengths and different expression promoters, independent one-sample t-tests against a hypothetical value of 0 were conducted, with p-values subsequently adjusted using the Benjamini–Hochberg False Discovery Rate procedure.

## Author Contributions

Conceptualization, S.E.B., N.A.K., M.V.S.; methodology, S.E.B., N.A.K., M.V.S.; validation, S.E.B.; formal analysis, S.E.B.; investigation, S.E.B., M.V.S.; writing—original draft preparation, S.E.B.; writing—review and editing, S.E.B., N.A.K., M.V.S.; visualization, S.E.B.; supervision, N.A.K., M.V.S.; funding acquisition, M.V.S. All authors have read and agreed to the published version of the manuscript.

## Institutional Review Board Statement

Not applicable.

## Informed Consent Statement

Not applicable.

## Data Availability Statement

Data are contained within the article and Supplementary Materials.

## Conflicts of Interest

The authors declare no conflicts of interest.

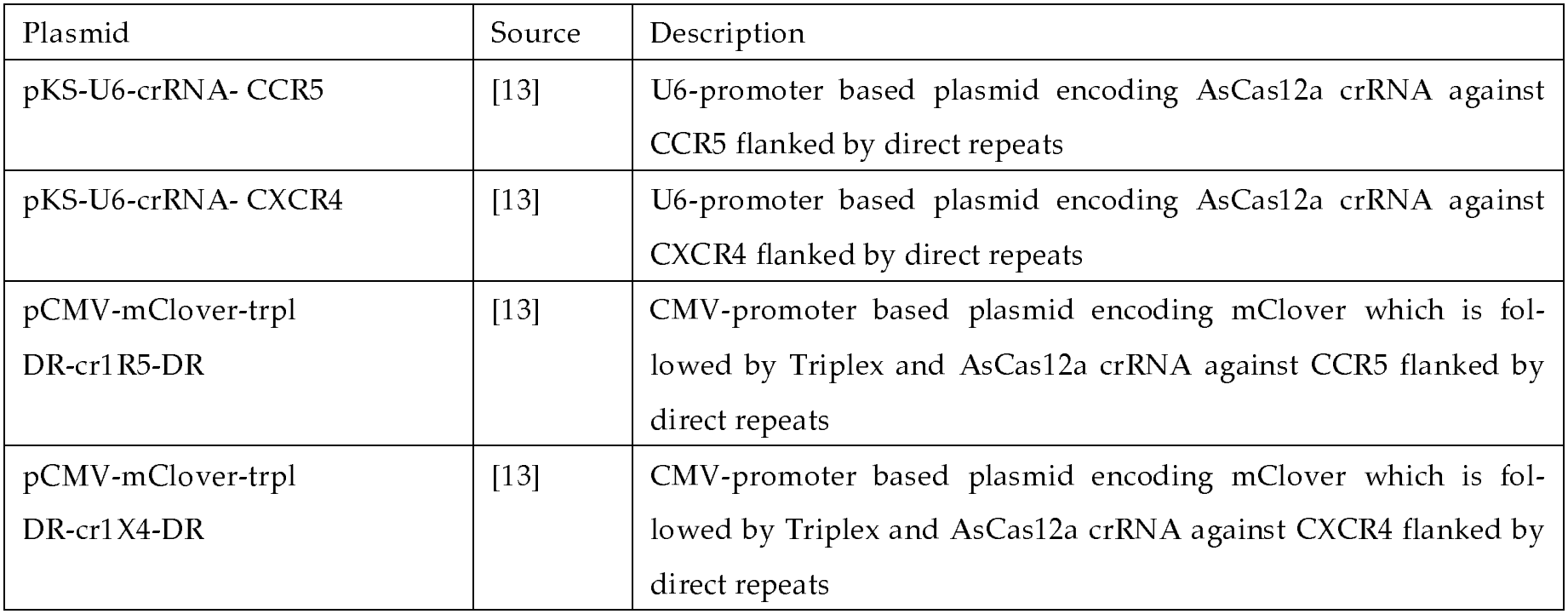
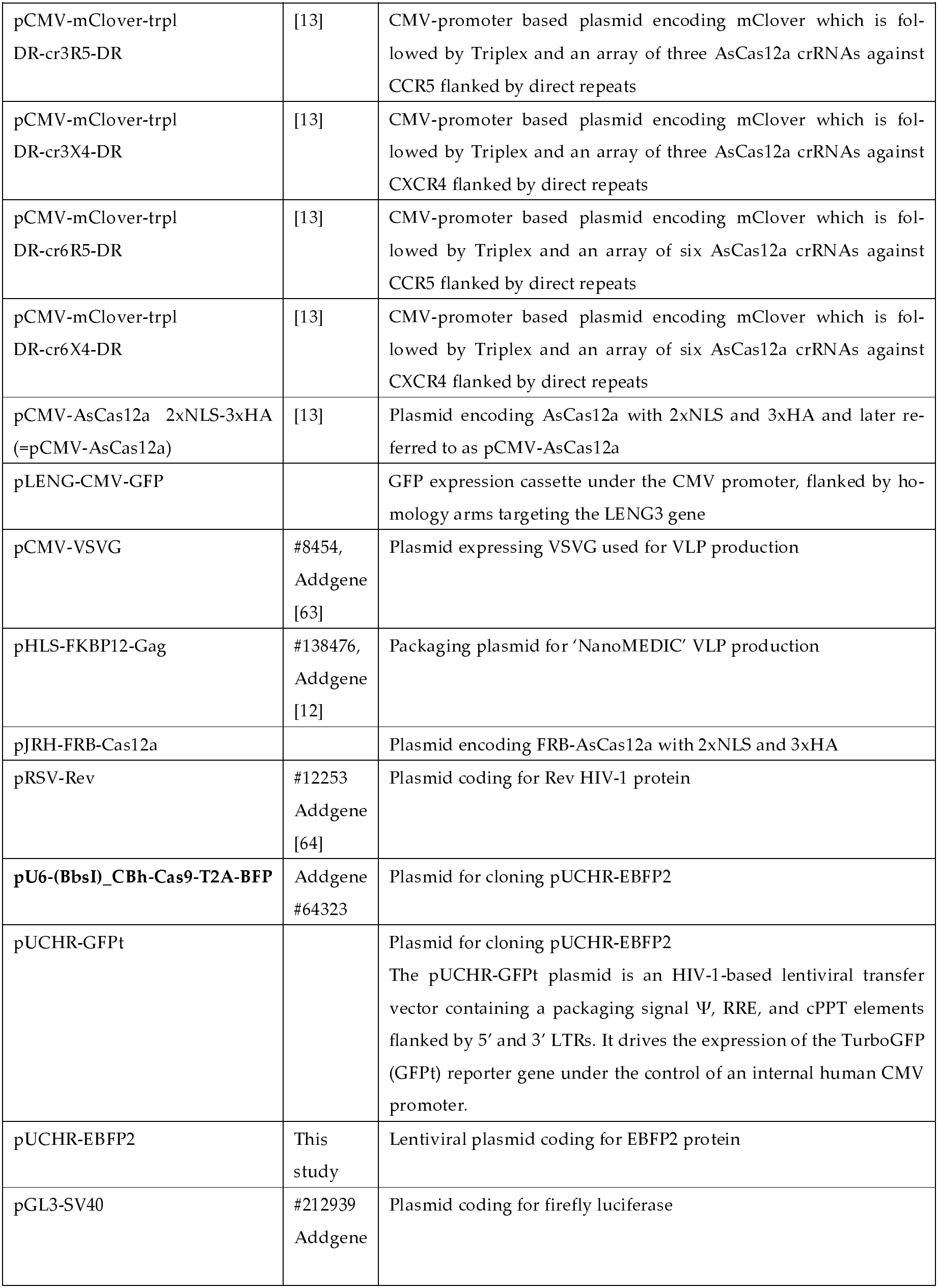

## Abbreviations

The following abbreviations are used in this manuscript:

VLP: Virus-Like Particle
qPCR: quantitative real-time Polymerase Chain Reaction
RNP: Ribonucleoprotein
PAM: Protospacer Adjacent Motif
RT-qPCR: Reverse Transcription-quantitative real-time Polymerase Chain Reaction
cDNA: complementary DNA
CCR5: C-C chemokine receptor type 5
CXCR4: C-X-C chemokine receptor type 4
RT: Reverse transcription
EV: extracellular vesicle

## References

1. Kim, M.-S.; Do, H.S.; Jang, H.Y.; Lee, K.E.; Lee, S.J. Recent Advances in CRISPR/Cas Technologies for Biological Discovery, Therapeutics, and Diagnostics. Biomol. 2026, Vol. 16, Page 1268 2026, 16, 1268, doi:10.3390/BIOM16091268.

2. Zetsche, B.; Gootenberg, J.S.; Abudayyeh, O.O.; Slaymaker, I.M.; Makarova, K.S.; Essletzbichler, P.; Volz, S.E.; Joung, J.; Van Der Oost, J.; Regev, A.;, et al. Cpf1 Is a Single RNA-Guided Endonuclease of a Class 2 CRISPR-Cas System. Cell 2015, 163, 759, doi:10.1016/J.CELL.2015.09.038.

3. Paul, B.; Montoya, G. CRISPR-Cas12a: Functional Overview and Applications. Biomed. J. 2020, 43, 8, doi:10.1016/J.BJ.2019.10.005.

4. Fonfara, I.; Richter, H.; BratoviÄ, M.; Le Rhun, A.; Charpentier, E. The CRISPR-Associated DNA-Cleaving Enzyme Cpf1 Also Processes Precursor CRISPR RNA. Nature 2016, 532, 517–521, doi:10.1038/NATURE17945.

5. Zetsche, B.; Heidenreich, M.; Mohanraju, P.; Fedorova, I.; Kneppers, J.; Degennaro, E.M.; Winblad, N.; Choudhury, S.R.; Abudayyeh, O.O.; Gootenberg, J.S.;, et al. Multiplex Gene Editing by CRISPR–Cpf1 Using a Single CrRNA Array. Nat. Biotechnol. 2016 351 2016, 35, 31–34, doi:10.1038/nbt.3737.

6. Safari, F.; Zare, K.; Negahdaripour, M.; Barekati-Mowahed, M.; Ghasemi, Y. CRISPR Cpf1 Proteins: Structure, Function and Implications for Genome Editing. 2019, 9, doi:10.1186/S13578-019-0298-7.

7. Yamano, T.; Nishimasu, H.; Zetsche, B.; Hirano, H.; Slaymaker, I.M.; Li, Y.; Fedorova, I.; Nakane, T.; Makarova, K.S.; Koonin, E. V.;, et al. Crystal Structure of Cpf1 in Complex with Guide RNA and Target DNA. Cell 2016, 165, 949, doi:10.1016/J.CELL.2016.04.003.

8. Liang, X.; Potter, J.; Kumar, S.; Zou, Y.; Quintanilla, R.; Sridharan, M.; Carte, J.; Chen, W.; Roark, N.; Ranganathan, S.; et al. Rapid and Highly Efficient Mammalian Cell Engineering via Cas9 Protein Transfection. 2015, 208, 44–53, doi:10.1016/J.JBIOTEC.2015.04.024.

9. Lingappa, J.R.; Reed, J.C.; Tanaka, M.; Chutiraka, K.; Robinson, B.A. How HIV-1 Gag Assembles in Cells: Putting Together Pieces of the Puzzle. Virus Res. 2014, 193, 89, doi:10.1016/J.VIRUSRES.2014.07.001.

10. Lyu, P.; Wang, L.; Lu, B. Virus-Like Particle Mediated CRISPR/Cas9 Delivery for Efficient and Safe Genome Editing. Life 2020, 10, 366, doi:10.3390/LIFE10120366.

11. Son, S.H.; Woo, S.; Choi, A.; Ahn, S.; Yoo, H.C. Advances in Engineered Virus-Like Particles for Genome Editing and Therapy. Biodrugs 2026, 40, 317, doi:10.1007/S40259-026-00767-Z.

12. Gee, P.; Lung, M.S.Y.; Okuzaki, Y.; Sasakawa, N.; Iguchi, T.; Makita, Y.; Hozumi, H.; Miura, Y.; Yang, L.F.; Iwasaki, M.;, et al. Extracellular Nanovesicles for Packaging of CRISPR-Cas9 Protein and SgRNA to Induce Therapeutic Exon Skipping. Nat. Commun. 2020 111 2020, 11, 1–18, doi:10.1038/s41467-020-14957-y.

13. Borovikova, S.E.; Shepelev, M. V.; Mazurov, D. V.; Kruglova, N.A. Efficient Genome Editing Using ‘NanoMEDIC’ AsCas12a-VLPs Produced with Pol II-Transcribed CrRNA. Int. J. Mol. Sci. 2024, 25, 12768, doi:10.3390/IJMS252312768/S1.

14. Vasanthakrishnan, M.K.; Hogg, M.; Liakath-Ali, K. RNA Detection Technologies: A MethodCentric Guide to Principles and Reproducibility. Bio-protocol 2026, 16, e5757, doi:10.21769/BIOPROTOC.5757.

15. Dang, Y.; Jia, G.; Choi, J.; Ma, H.; Anaya, E.; Ye, C.; Shankar, P.; Wu, H. Optimizing SgRNA Structure to Improve CRISPR-Cas9 Knockout Efficiency. Genome Biol. 2015, 16, 280, doi:10.1186/S13059-015-0846-3.

16. Banskota, S.; Raguram, A.; Suh, S.; Du, S.W.; Davis, J.R.; Choi, E.H.; Wang, X.; Nielsen, S.C.; Newby, G.A.; Randolph, P.B.;, et al. Engineered Virus-like Particles for Efficient in Vivo Delivery of Therapeutic Proteins. Cell 2022, 185, 250, doi:10.1016/J.CELL.2021.12.021.

17. Knopp, Y.; Geis, F.K.; Heckl, D.; Horn, S.; Neumann, T.; Kuehle, J.; Meyer, J.; Fehse, B.; Baum, C.; Morgan, M.;, et al. Transient Retrovirus-Based CRISPR/Cas9 All-in-One Particles for Efficient, Targeted Gene Knockout. Mol. Ther. Nucleic Acids 2018, 13, 256–274, doi:10.1016/J.OMTN.2018.09.006.

18. Liu, Z.; Chen, S.; Jin, X.; Wang, Q.; Yang, K.; Li, C.; Xiao, Q.; Hou, P.; Liu, S.; Wu, S.;, et al. Genome Editing of the HIV Co-Receptors CCR5 and CXCR4 by CRISPR-Cas9 Protects CD4+ T Cells from HIV-1 Infection. Cell Biosci. 2017, 7, 47, doi:10.1186/S13578-017-0174-2.

19. Zhang, W.; Zhang, J.; Zhang, Q.; Hu, F.; Gu, Y. Highly Specific Real-Time Quantification of Diverse MicroRNAs in Human Samples Using Universal Primer Set Frame. Anal. Biochem. 2018, 543, 71–78.

20. Yang, L.H.; Wang, S.L.; Tang, L.L.; Liu, B.; Ye, W. Le; Wang, L.L.; Wang, Z.Y.; Zhou, M.T.; Chen, B.C. Universal Stem-Loop Primer Method for Screening and Quantification of MicroRNA. PLoS One 2014, 9, e115293, doi:10.1371/JOURNAL.PONE.0115293.

21. Pfaffl, M.W. A New Mathematical Model for Relative Quantification in Real-Time RT–PCR. Nucleic Acids Res. 2001, 29, e45, doi:10.1093/NAR/29.9.E45.

22. Webb, J.A.; Jones, C.P.; Parent, L.J.; Rouzina, I.; Musier-Forsyth, K. Distinct Binding Interactions of HIV-1 Gag to Psi and Non-Psi RNAs: Implications for Viral Genomic RNA Packaging. RNA 2013, 19, 1078, doi:10.1261/RNA.038869.113.

23. Barczak, W.; Suchorska, W.; Rubiś, B.; Kulcenty, K. Universal Real-Time PCR-Based Assay for Lentiviral Titration. Mol. Biotechnol. 2014 572 2014, 57, 195–200, doi:10.1007/S12033-014-9815-4.

24. Ma, H.; Tu, L.C.; Naseri, A.; Huisman, M.; Zhang, S.; Grunwald, D.; Pederson, T. CRISPR-Cas9 Nuclear Dynamics and Target Recognition in Living Cells. J. Cell Biol. 2016, 214, 529–537, doi:10.1083/JCB.201604115.

25. Qiao, J.; Lin, S.; Sun, W.; Ma, L.; Liu, Y. A Method for the Quantitative Detection of Cas12a Ribonucleoproteins. Chem. Commun. (Camb). 2020, 56, 12616–12619, doi:10.1039/D0CC04019C.

26. Chen, C.; Ridzon, D.A.; Broomer, A.J.; Zhou, Z.; Lee, D.H.; Nguyen, J.T.; Barbisin, M.; Xu, N.L.; Mahuvakar, V.R.; Andersen, M.R.;, et al. Real-Time Quantification of MicroRNAs by Stem–Loop RT–PCR. Nucleic Acids Res. 2005, 33, e179, doi:10.1093/NAR/GNI178.

27. Raguram, A.; An, M.; Chen, P.Z.; Liu, D.R. Directed Evolution of Engineered Virus-like Particles with Improved Production and Transduction Efficiencies. Nat. Biotechnol. 2025, 43, 1635–1647, doi:10.1038/S41587-024-02467-X.

28. Xie, C.; Chen, Y.L.; Wang, D.F.; Wang, Y.L.; Zhang, T.P.; Li, H.; Liang, F.; Zhao, Y.; Zhang, G.Y. SgRNA Expression of CRIPSR-Cas9 System Based on MiRNA Polycistrons as a Versatile Tool to Manipulate Multiple and Tissue-Specific Genome Editing. Sci. Reports 2017 71 2017, 7, 5795-, doi:10.1038/s41598-017-06216-w.

29. Lyu, P.; Javidi-Parsijani, P.; Atala, A.; Lu, B. Delivering Cas9/SgRNA Ribonucleoprotein (RNP) by LentiviralCapsid-Based Bionanoparticles for Efficient ‘Hit-and-Run’ Genome Editing. Nucleic Acids Res. 2019, 47, doi:10.1093/NAR/GKZ605.

30. Oscorbin, I.P.; Filipenko, M.L. M-MuLV Reverse Transcriptase: Selected Properties and Improved Mutants. Comput. Struct. Biotechnol. J. 2021, 19, 6315, doi:10.1016/J.CSBJ.2021.11.030.

31. Mangeot, P.E.; Risson, V.; Fusil, F.; Marnef, A.; Laurent, E.; Blin, J.; Mournetas, V.; Massouridès, E.; Sohier, T.J.M.; Corbin, A.;, et al. Genome Editing in Primary Cells and in Vivo Using Viral-Derived Nanoblades Loaded with Cas9-SgRNA Ribonucleoproteins. Nat. Commun. 2019 101 2019, 10, 1–15, doi:10.1038/s41467-018-07845-z.

32. Yadav, M.; Atala, A.; Lu, B. Developing All-in-One Virus-like Particles for Cas9 MRNA/Single Guide RNA Co-Delivery and Aptamer-Containing Lentiviral Vectors for Improved Gene Expression. Int. J. Biol. Macromol. 2022, 209, 1260–1270, doi:10.1016/j.ijbiomac.2022.04.114.

33. Lu, Z.; Yao, X.; Lyu, P.; Yadav, M.; Yoo, K.; Atala, A.; Lu, B. Lentiviral Capsid-Mediated Streptococcus Pyogenes Cas9 Ribonucleoprotein Delivery for Efficient and Safe Multiplex Genome Editing. Cris. J. 2021, 4, 914–928, doi:10.1089/CRISPR.2020.0106.

34. An, M.; Raguram, A.; Du, S.W.; Banskota, S.; Davis, J.R.; Newby, G.A.; Chen, P.Z.; Palczewski, K.; Liu, D.R. Engineered Virus-like Particles for Transient Delivery of Prime Editor Ribonucleoprotein Complexes in Vivo. Nat. Biotechnol. 2024 4210 2024, 42, 1526–1537, doi:10.1038/s41587-023-02078-y.

35. Geilenkeuser, J.; Armbrust, N.; Steinmaßl, E.; Du, S.W.; Schmidt, S.; Binder, E.M.H.; Li, Y.; Warsing, N.W.; Wendel, S.V.; von der Linde, F.;, et al. Engineered Nucleocytosolic Vehicles for Loading of Programmable Editors. Cell 2025, 188, 2637–2655.e31, doi:10.1016/j.cell.2025.03.015.

36. Liu, B.; Klatt, D.; Harris, C.; McGuinness, M.; Brendel, C.; Williams, D.A. Optimized Lentivirus-Derived Virus-like Particles for Efficient Delivery of Cas9-Based Genome Editors. Nucleic Acids Res. 2026, 54, doi:10.1093/NAR/GKAG500.

37. Geraerts, M.; Willems, S.; Baekelandt, V.; Debyser, Z.; Gijsbers, R. Comparison of Lentiviral Vector Titration Methods. BMC Biotechnol. 2006, 6, 34, doi:10.1186/1472-6750-6-34.

38. Baron, Y.; Sens, J.; Lange, L.; Nassauer, L.; Klatt, D.; Hoffmann, D.; Kleppa, M.J.; Barbosa, P.V.; Keisker, M.; Steinberg, V.;, et al. Improved Alpharetrovirus-Based Gag.MS2 Particles for Efficient and Transient Delivery of CRISPR-Cas9 into Target Cells. Mol. Ther. Nucleic Acids 2022, 27, 810, doi:10.1016/J.OMTN.2021.12.033.

39. Hamilton, J.R.; Chen, E.; Perez, B.S.; Sandoval Espinoza, C.R.; Kang, M.H.; Trinidad, M.; Ngo, W.; Doudna, J.A. In Vivo Human T Cell Engineering with Enveloped Delivery Vehicles. Nat. Biotechnol. 2024 4211 2024, 42, 1684–1692, doi:10.1038/s41587-023-02085-z.

40. de Jong, O.G.; Murphy, D.E.; Mäger, I.; Willms, E.; Garcia-Guerra, A.; Gitz-Francois, J.J.; Lefferts, J.; Gupta, D.; Steenbeek, S.C.; van Rheenen, J.;, et al. A CRISPR-Cas9-Based Reporter System for Single-Cell Detection of Extracellular Vesicle-Mediated Functional Transfer of RNA. Nat. Commun. 2020, 11, 1113, doi:10.1038/S41467-020-14977-8.

41. Pinheiro, C.; Guilbert, N.; Lippens, L.; Roux, Q.; Boiy, R.; Fischer, S.; Van Dorpe, S.; De Craene, B.; Berx, G.; Boterberg, T.;, et al. Identification and Validation of Extracellular Vesicle Reference Genes for the Normalization of RT-QPCR Data. J. Extracell. Vesicles 2024, 13, doi:10.1002/JEV2.12421.

42. Leandro, K.; Rufino-Ramos, D.; Lopes, S.M.; Silva, F.S.; Rodrigues-Santos, P.; Silva, A.C.; Fernandes, A.R.; Henriques, C.; Pereira, D.; Lobo, D.;, et al. Extracellular Vesicles-Mediated Delivery of SpCas9 RNPs for Therapeutic Gene Editing in Spinocerebellar Ataxia Type 3. Biomaterials 2026, 331, 124119, doi:10.1016/J.BIOMATERIALS.2026.124119.

43. Lenart, M.; Siemińska, I.; Szatanek, R.; Mordel, A.; Szczepanik, A.; Rubinkiewicz, M.; Siedlar, M.; Baj-Krzyworzeka, M. Identification of MiRNAs Present in Cell- and Plasma-Derived Extracellular Vesicles—Possible Biomarkers of Colorectal Cancer. Cancers (Basel). 2024, 16, 2464, doi:10.3390/CANCERS16132464/S1.

44. Muriaux, D.; Rein, A. Encapsidation and Transduction of Cellular Genes by Retroviruses. Front. Biosci. 2003, 8, doi:10.2741/950.

45. Onafuwa-Nuga, A.A.; King, S.R.; Telesnitsky, A. Nonrandom Packaging of Host RNAs in Moloney Murine Leukemia Virus. J. Virol. 2005, 79, 13528, doi:10.1128/JVI.79.21.13528-13537.2005.

46. Cen, S.; Javanbakht, H.; Kim, S.; Shiba, K.; Craven, R.; Rein, A.; Ewalt, K.; Schimmel, P.; Musier-Forsyth, K.; Kleiman, L. Retrovirus-Specific Packaging of Aminoacyl-TRNA Synthetases with Cognate Primer TRNAs. J. Virol. 2002, 76, 13111, doi:10.1128/JVI.76.24.13111-13115.2002.

47. Tian, C.; Wang, T.; Zhang, W.; Yu, X.F. Virion Packaging Determinants and Reverse Transcription of SRP RNA in HIV-1 Particles. Nucleic Acids Res. 2007, 35, 7288, doi:10.1093/NAR/GKM816.

48. Sharbati-Tehrani, S.; Kutz-Lohroff, B.; Bergbauer, R.; Scholven, J.; Einspanier, R. MiR-Q: A Novel Quantitative RT-PCR Approach for the Expression Profiling of Small RNA Molecules Such as MiRNAs in a Complex Sample. BMC Mol. Biol. 2008, 9, 34, doi:10.1186/1471-2199-9-34.

49. Abbastabar, M.; Sarfi, M.; Golestani, A.; Karimi, A.; Pourmand, G.; Khalili, E. Tumor-Derived Urinary Exosomal Long Non-Coding RNAs as Diagnostic Biomarkers for Bladder Cancer. EXCLI J. 2020, 19, 301, doi:10.17179/EXCLI2019-1683.

50. Kovaleski, B.J.; Kennedy, R.; Hong, M.K.; Datta, S.A.; Kleiman, L.; Rein, A.; Musier-Forsyth, K. In Vitro Characterization of the Interaction between HIV-1 Gag and Human Lysyl-TRNA Synthetase. J. Biol. Chem. 2006, 281, 19449–19456, doi:10.1074/JBC.M601189200.

51. Vinje, M.A.; Friedman, D.A. Exogenous Spike-in Mouse RNAs for Accurate Differential Gene Expression Analysis in Barley Using RT-QPCR. Biol. Methods Protoc. 2023, 8, bpad034, doi:10.1093/BIOMETHODS/BPAD034.

52. Roberts, T.C.; Coenen-Stass, A.M.L.; Wood, M.J.A. Assessment of RT-QPCR Normalization Strategies for Accurate Quantification of Extracellular MicroRNAs in Murine Serum. PLoS One 2014, 9, e89237, doi:10.1371/JOURNAL.PONE.0089237.

53. Roberts, T.C.; Coenen-Stass, A.M.L.; Betts, C.A.; Wood, M.J.A. Detection and Quantification of Extracellular MicroRNAs in Murine Biofluids. Biol. Proced. Online 2014 161 2014, 16, 5-, doi:10.1186/1480-9222-16-5.

54. Geeurickx, E.; Tulkens, J.; Dhondt, B.; Van Deun, J.; Lippens, L.; Vergauwen, G.; Heyrman, E.; De Sutter, D.; Gevaert, K.; Impens, F.;, et al. The Generation and Use of Recombinant Extracellular Vesicles as Biological Reference Material. Nat. Commun. 2019, 10, 3288–3288, doi:10.1038/S41467-019-11182-0.

55. Johnston, S.; Gallaher, Z.; Czaja, K. Exogenous Reference Gene Normalization for Real-Time Reverse Transcription-Polymerase Chain Reaction Analysis under Dynamic Endogenous Transcription. Neural Regen. Res. 2012, 7, 1064, doi:10.3969/J.ISSN.1673-5374.2012.14.004.

56. Bhattarai, K.; Slade, A.; Holcik, M. Cost-Effective Method for Using Cross-Species Spike-In RNA for Normalization and Quantification in Polysome Profiling Experiments. Genes (Basel). 2025, 16, 1354, doi:10.3390/GENES16111354.

57. Ostermann, P.N.; Ritchie, A.; Ptok, J.; Schaal, H. Let It Go: HIV-1 Cis -Acting Repressive Sequences. J. Virol. 2021, 95, doi:10.1128/JVI.00342-21;WGROUP:STRING:PUBLICATION.

58. Gruber, C.G. Molecular Engineering of Nucleocytoplasmic Shuttling CRISPR/Cas13d for Next-Generation RNA Targeting. 2023.

59. Hendel, A.; Bak, R.O.; Clark, J.T.; Kennedy, A.B.; Ryan, D.E.; Roy, S.; Steinfeld, I.; Lunstad, B.D.; Kaiser, R.J.; Wilkens, A.B.;, et al. Chemically Modified Guide RNAs Enhance CRISPR-Cas Genome Editing in Human Primary Cells. Nat. Biotechnol. 2015, 33, 985, doi:10.1038/NBT.3290.

60. Bin Moon, S.; Lee, J.M.; Kang, J.G.; Lee, N.E.; Ha, D.I.; Kim, D.Y.; Kim, S.H.; Yoo, K.; Kim, D.; Ko, J.H.;, et al. Highly Efficient Genome Editing by CRISPR-Cpf1 Using CRISPR RNA with a Uridinylate-Rich 3′-Overhang. Nat. Commun. 2018, 9, 3651, doi:10.1038/S41467-018-06129-W.

61. Gao, Z.; Herrera-Carrillo, E.; Berkhout, B. Delineation of the Exact Transcription Termination Signal for Type 3 Polymerase III. Mol. Ther. Nucleic Acids 2017, 10, 36, doi:10.1016/J.OMTN.2017.11.006.

62. Campa, C.C.; Weisbach, N.R.; Santinha, A.J.; Incarnato, D.; Platt, R.J. Multiplexed Genome Engineering by Cas12a and CRISPR Arrays Encoded on Single Transcripts. 2019, 16, 887–893.

63. Stewart, S.A.; Dykxhoorn, D.M.; Palliser, D.; Mizuno, H.; Yu, E.Y.; An, D.S.; Sabatini, D.M.; Chen, I.S.Y.; Hahn, W.C.; Sharp, P.A.;, et al. Lentivirus-Delivered Stable Gene Silencing by RNAi in Primary Cells. RNA 2003, 9, 493–501, doi:10.1261/RNA.2192803.

64. Dull, T.; Zufferey, R.; Kelly, M.; Mandel, R.J.; Nguyen, M.; Trono, D.; Naldini, L. A Third-Generation Lentivirus Vector with a Conditional Packaging System. J. Virol. 1998, 72, 8463–8471, doi:10.1128/JVI.72.11.8463-8471.1998.

