## Supplementary for "Quantitative PCR detection of AsCas12a crRNA in cells and virus-like particles"

### **Supplementary materials**

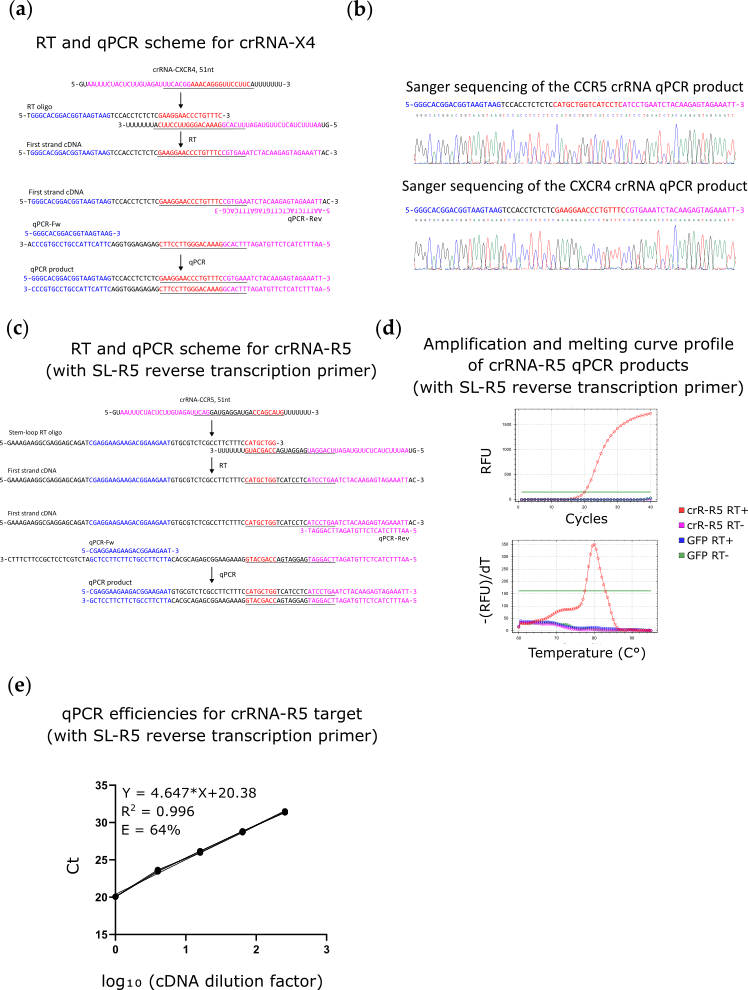

**Figure S1.** (a) Schematic diagram of RT and qPCR for the detection of crRNA-X4 with linear primer. (b) Sanger sequencing of crRNA-R5 and crRNA-X4 PCR amplification products. (c) Schematic diagram of RT and qPCR for the detection of crRNA-R5 with stem-loop primer. In diagrams (a) and (c), crRNAs are transcribed from the U6 promoter; the spacer sequence is underlined, the region complementary to the RT primer is in red, and the qPCR primers are in pink and blue. (d) Amplification and melting curves for crRNA-R5 detection for RT with stem-loop primer. Total RNA from 293T cells transfected with plasmid for expression of GFP alone or together with crRNA expression plasmid was reverse transcribed with the stem-loop primer shown in panel (c). Colors indicate the RNA samples: GFP – GFP only, crR – GFP and crRNA. (RT+ and RT−) indicate the presence or absence of MMLV reverse transcriptase. (e) Linear regression and qPCR efficiency analysis of crRNA-R5 amplification after RT with the stem-loop primer. Standard curves were generated using a 4-fold serial dilution of total RNA from 293T cells transfected with the crRNA-R5.

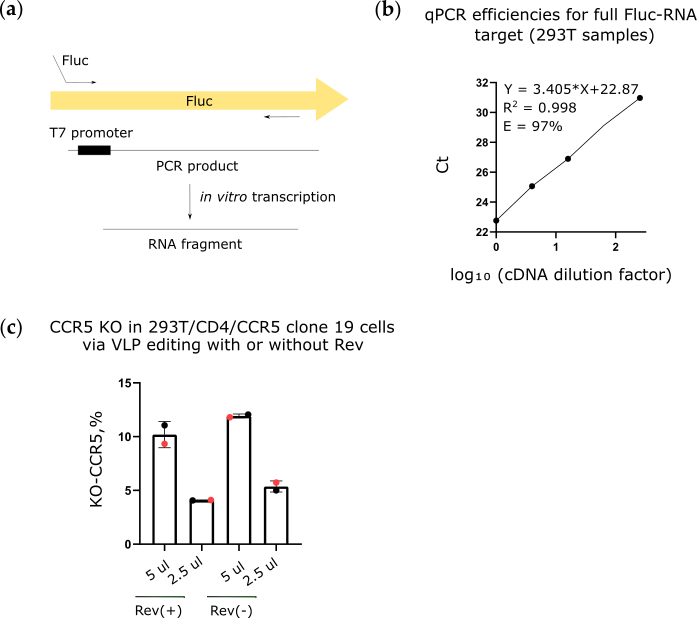

**Figure S2.** Optimization and analysis of reference genes for normalization. (a) Schematic diagram of spike-in control RNA (FLuc cDNA fragment) in vitro transcription. (b) Linear regression and qPCR efficiency analysis of the FLuc cDNA specific primers. Standard curves were generated using a 4-fold serial dilution of total RNA from 293T transfected with FLuc encoding plasmid pGL3-SV40. Linear regression equations, coefficients of determination (R^2^), and calculated amplification efficiencies (E) are displayed for Fluc-RNA primer sets. (c) Knockout of the CCR5 gene in 293T/CD4/CCR5 clone 19 cells after transduction with VLPs carrying the lentiviral reporter, produced in the presence (+) or absence (-) of Rev encoding plasmid.

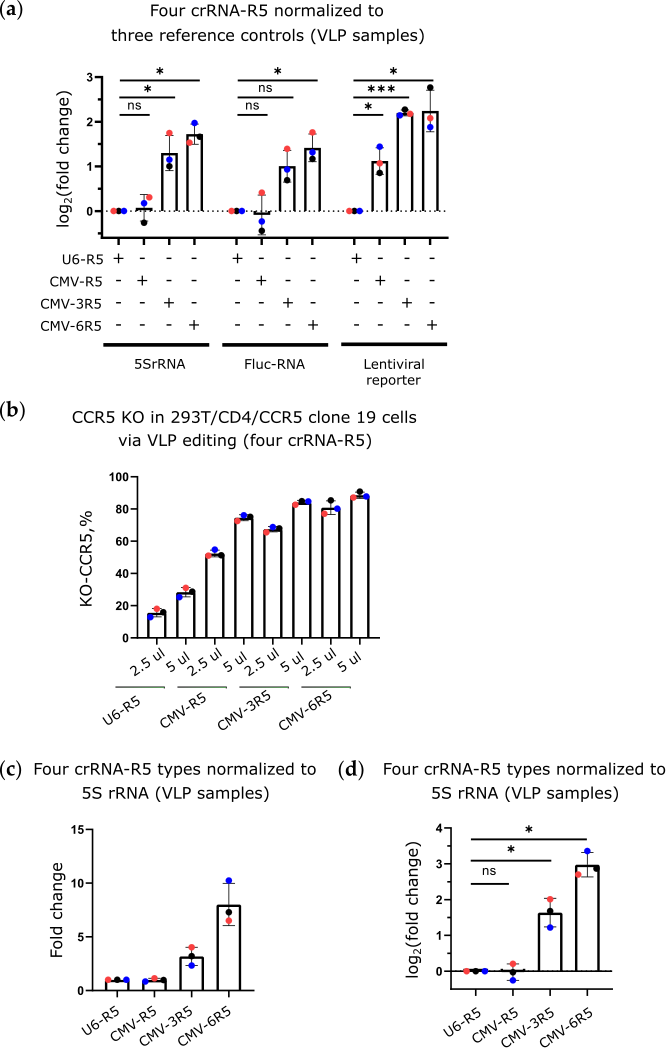

**Figure S3.** (a) Comparison of log_2_-fold changes of crRNA-R5 level in VLP samples produced from plasmids with pol III (pU6-R5) and pol II (pCMV) promoters, featuring a single spacer (CMV-1xR5), three spacers (CMV-3xR5), or six spacers (CMV-6xR5). Three normalization methods were used for comparison: by 5S rRNA, Fluc-RNA, and lentiviral reporter RNA (Ψ-signal). The U6-R5 sample was a control variant for Pfaffl method normalization. Each sample was compared to U6-R5 (hypothetical 0) using a one-sample *t*-test. All *p*-values were adjusted for multiple comparisons using the Benjamini–Hochberg procedure. (b) Knockout of the CCR5 gene in 293T/CD4/CCR5 clone 19 cells on day six post-transduction using the VLPs analyzed in panels (c) and (d). (c) Comparison of fold changes of crRNA-R5 levels in the indicated VLP samples. Data were normalized to 5S rRNA. The U6-R5 sample was used as a control for Pfaffl method normalization. (d) Comparison of log_2_-fold changes of crRNA-R5 in the indicated VLP samples. Each sample was compared to U6-R5 (hypothetical 0) using a one-sample *t*-test. All *p*-values were adjusted for multiple comparisons using the Benjamini–Hochberg procedure. For experiments involving statistical comparisons, *p*-values are categorized by significance thresholds as follows: (*) *p* < 0.05, (***) *p* < 0.001, (****) *p* < 0.0001; ns, not significant.

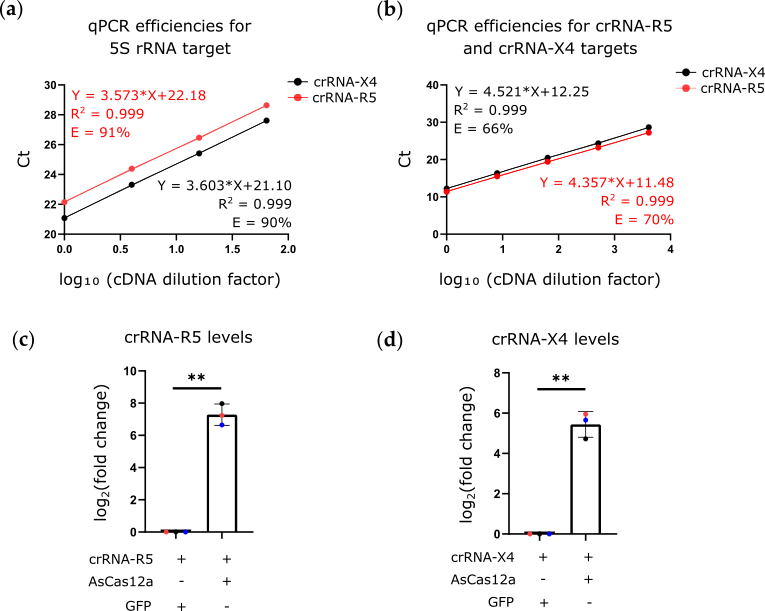

**Figure S4.** (a) Linear regression and qPCR efficiency analysis of 5S rRNA primers (cDNA from primer mixture dN10+R5 or dN10+X4). Standard curves were generated using a 4-fold serial dilution of RT samples generated on the template of total RNA from 293T cells transfected with crRNA-X4 and crRNA-R5 expression plasmids. (b) Linear regression and qPCR efficiency analysis of crRNA-R5 and crRNA-X4 specific primers. Standard curves were generated using a 4-fold serial dilution of RT samples generated on the template of total RNA from 293T cells transfected with the indicated crRNA expression plasmids. For both figures detailing efficiency calculations, the linear regression equations, coefficients of determination (R²), and calculated amplification efficiencies (E) are displayed directly on the plots. Comparison of log_2_-fold changes of crRNA-R5 (c) and crRNA-X4 (d) levels in 293T cells with or without AsCas12a. GFP indicates the presence of GFP-encoding plasmid. Statistical comparison between samples was performed using a one-sample *t*-test against 0 (control variant without AsCas12a). *p* < 0.05 was considered statistically significant (**, *p* < 0.01).

### Supplementary tables

Table S1. Sequences of protospacers for target loci.

| Name of crRNA | Target locus | protospacer, PAM | Source |
| --- | --- | --- | --- |
| crR-CCR5 | CCR5 | TTTAtcaggatgaggatgaccagcatg | CCR5‐2 [9] |
| crR-CXCR4 | CXCR4 | TTTCttcacggaaacagggttccttca | CXCR4-3 [9] |

Table S2. Oligonucleotides used for cloning and amplification.

| Oligonucleotide | Sequence | Description |
| --- | --- | --- |
| 5’EcoRI-Kozak-EBFP2 | TTCGAATTCGTTTGCCACCATGGTGAGCAAGGGCGA | Cloning EBFP2 sequence into pUCHR vector |
| 3’PspXI-EBFP2 | GATACTCGAGCCCGGGTCACTTGTACAGCTCGTCCA | Cloning EBFP2 sequence into pUCHR vector |
| RT-CCR5#2 (RT-R5) | TGGGCACGGACGGTAAGTAAGTCCACCTCTCTCCATGCTGGTCATCCTC | Specific linear primer for reverse transcription of Cas12a guide RNA targeting the *CCR5* gene |
| RT-CXCR4#3  (RT-X4) | GATTTAATCTGTATCAGGCTGTGGGCACGGACGGTAAGTAAGTCCACCTCTCTC | Specific linear primer for reverse transcription of Cas12a guide RNA targeting the *CXCR4* gene |
| 5'Universal-rev | GGGCACGGACGGTAAGTAAG | Forward qPCR primer targeting a universal fragment in Cas12a crRNA cDNA fragment |
| RT-crRNA-R5-SL | GAAAGAAGGCGAGGAGCAGATCGAGGAAGAAGACGGAAGAATGTGCGTCTCGCCTTCTTTCCATGCTGG | Specific stem-loop primer for reverse transcription of Cas12a guide RNA targeting the CCR5 gene |
| qPCR-SL-rev | CGAGGAAGAAGACGGAAGAAT | Forward qPCR primer targeting a fragment in stem-loop RT-primer |
| 3'crRNACCR5#2-long | AATTTCTACTCTTGTAGATTCAGGAT | Reverse qPCR primer targeting the Cas12a crRNA against the *CCR5* gene |
| 3'crRNACXCR4#3-long | AATTTCTACTCTTGTAGATTTCACG | Reverse qPCR primer targeting the Cas12a crRNA against the *CXCR4* gene |
| 5S-rRNA-fw | GCCCGATCTCGTCTGATCT | Forward qPCR primer targeting 5S rRNA |
| 5S-rRNA-rev | AGCCTACAGCACCCGGTATT | Reverse qPCR primer targeting 5S rRNA |
| T7-Fluc-For | TGTAATACGACTCACTATAGGGAAAAAGTTGCGCGGAGGA | Forward primer for firefly luciferase PCR fragment amplification with T7 promoter |
| T7-Fluc-Rev | CCTTTATGAGGATCTCTCTG | Reverse primer for amplification of the firefly luciferase PCR fragment |
| Fluc-for | GCG CGG AGG AGT TGT GTT | Forward qPCR primer targeting a firefly luciferase gene fragment |
| Fluc-rev | TCT GAT TTT TCT TGC GTC GAG TT | Reverse qPCR primer targeting a firefly luciferase gene fragment |
| PSI-Fw | CAGGACTCGGCTTGCTGAAG | Forward qPCR primer targeting the psi-signal of the lentiviral reporter. |
| PSI-Rv | GCACCCATCTCTCTCCTTCTAGC | Reverse qPCR primer targeting the psi-signal of the lentiviral reporter. |

Supplementary Table S3. Plasmid constructs obtained and/or used in this study.

| Plasmid | Source | Description |
| --- | --- | --- |
| pKS-U6-crRNA- CCR5 | [9] | U6-promoter based plasmid encoding AsCas12a crRNA against CCR5 flanked by direct repeats |
| pKS-U6-crRNA- CXCR4 | [9] | U6-promoter based plasmid encoding AsCas12a crRNA against CXCR4 flanked by direct repeats |
| pCMV-mClover-trpl DR-cr1R5-DR | [9] | CMV-promoter based plasmid encoding mClover which is followed by Triplex and AsCas12a crRNA against CCR5 flanked by direct repeats |
| pCMV-mClover-trpl DR-cr1X4-DR | [9] | CMV-promoter based plasmid encoding mClover which is followed by Triplex and AsCas12a crRNA against CXCR4 flanked by direct repeats |
| pCMV-mClover-trpl DR-cr3R5-DR | [9] | CMV-promoter based plasmid encoding mClover which is followed by Triplex and an array of three AsCas12a crRNAs against CCR5 flanked by direct repeats |
| pCMV-mClover-trpl DR-cr3X4-DR | [9] | CMV-promoter based plasmid encoding mClover which is followed by Triplex and an array of three AsCas12a crRNAs against CXCR4 flanked by direct repeats |
| pCMV-mClover-trpl DR-cr6R5-DR | [9] | CMV-promoter based plasmid encoding mClover which is followed by Triplex and an array of six AsCas12a crRNAs against CCR5 flanked by direct repeats |
| pCMV-mClover-trpl DR-cr6X4-DR | [9] | CMV-promoter based plasmid encoding mClover which is followed by Triplex and an array of six AsCas12a crRNAs against CXCR4 flanked by direct repeats |
| pCMV-AsCas12a 2xNLS-3xHA (=pCMV-AsCas12a) | [9] | Plasmid encoding AsCas12a with 2xNLS and 3xHA and later referred to as pCMV-AsCas12a |
| pLENG-CMV-GFP |  | GFP expression cassette under the CMV promoter, flanked by homology arms targeting the LENG3 gene |
| pCMV-VSVG | #8454, Addgene [32] | Plasmid expressing VSVG used for VLP production |
| pHLS-FKBP12-Gag | #138476, Addgene  [8] | Packaging plasmid for ‘NanoMEDIC’ VLP production |
| pJRH-FRB-Cas12a | This study | Plasmid encoding FRB-AsCas12a with 2xNLS and 3xHA |
| pRSV-Rev | #12253  Addgene [33] | Plasmid coding for Rev HIV-1 protein |
| pU6-(BbsI)_CBh-Cas9-T2A-BFP | Addgene #64323 | Plasmid for cloning pUCHR-EBFP2 |
| pUCHR-GFPt |  | Plasmid for cloning pUCHR-EBFP2  The pUCHR-GFPt plasmid is an HIV-1-based lentiviral transfer vector containing a packaging signal Ψ, RRE, and cPPT elements flanked by 5’ and 3’ LTRs. It drives the expression of the TurboGFP (GFPt) reporter gene under the control of an internal human CMV promoter. |
| pUCHR-EBFP2 | This study | Lentiviral plasmid coding for EBFP2 protein |
| pGL3-SV40 | #212939  Addgene | Plasmid coding for firefly luciferase |
